# scPRIME: path-based regulatory inference and multi-entity embedding for single-cell chromatin accessibility

**DOI:** 10.64898/2026.12.28.777128

**Authors:** Xize Du, Jianxin Wang

## Abstract

Single-cell ATAC-seq (scATAC-seq) measures chromatin accessibility in individual cells and is widely used to study cellular heterogeneity and transcription factor (TF) regulation. Most existing methods learn cell representations from a sparse cell-by-peak matrix and infer TF activity in a separate downstream analysis, while graph embedding methods that place cells and genomic features in a shared space rely on uniform negative sampling and relate cells to motifs by direct distance rather than through accessible peaks. We present scPRIME (single-cell Path-based Regulatory Inference and Multi-entity Embedding), a heterogeneous graph method that models cells, peaks and TF motifs in a unified regulatory graph. An adaptive negative sampling module learns multi-entity embeddings from cell–peak and peak–motif edges by prioritizing hard negative peaks in sparse data, and a path-based regulatory inference module infers the unobserved relations between cells and TF motifs as paths through accessible peaks rather than as distances in the shared space. Across ten scATAC-seq datasets and eight competing methods, scPRIME achieves the best overall clustering performance, has low runtime and memory cost and supports batch correction. In human hematopoiesis, it ranks a canonical regulator family first for all nine cell types and pinpoints cell-type-accessible supporting enhancers supported by ENCODE ChIP-seq. In human cortex multiome data, its inferred TF activities correlate best with paired RNA expression and resolve cell-type-specific cis-regulatory circuits linking TFs, enhancers and target genes.

## 1 Introduction

Transcription factors (TFs) bind cis-regulatory DNA to control the gene expression programs that define cell identity, and chromatin accessibility marks these cis-regulatory elements [1]. Single-cell assay for transposase-accessible chromatin using sequencing (scATAC-seq) measures chromatin accessibility in individual cells and has become a central assay for resolving cellular heterogeneity and reconstructing developmental trajectories [2–4]. However, scATAC-seq data are high-dimensional and sparse, because accessibility is measured across hundreds of thousands of candidate regulatory regions while each cell contributes only a small number of fragments [5]. A key challenge is therefore to recover cell-state structure from this sparse signal while preserving the regulatory information that links accessible regions to TFs.

Existing methods can be broadly grouped into three categories. Matrix-based methods, such as principal component analysis (PCA), ArchR, SnapATAC2 and scAGDE, learn cell representations directly from the cell-by-peak matrix [6–8]; the TFs that drive accessibility are then inferred by separate motif enrichment analysis, because peak sequences are not part of the model. Sequence-based methods incorporate DNA sequence: chromVAR summarizes accessibility over peaks sharing a TF motif [9], scBasset predicts accessibility from peak sequences with a convolutional neural network [10], and CellSpace jointly embeds cells and k-mers [11]. These methods either compress cells into motif-level summaries that separate related cell states less effectively, or require training deep sequence models whose features do not map cleanly onto individual TFs. Graph-based methods, such as SIMBA, embed cells and genomic features into a common latent space [12]. However, in sparse scATAC-seq data, uniform negative sampling draws mostly trivial background peaks that provide limited signal for separating closely related cell states. More fundamentally, any bilinear objective over observed cell–peak and peak–motif edges is invariant under contravariant basis transformations (**Z**_*C*_**G, Z**_*P*_ **G**^*−⊤*^, **Z** _*ℳ*_**G**) for invertible **G** *∈* ℝ^*d×d*^: cells and motifs reside in covariant coordinates whereas peaks reside in dual contravariant coordinates, so direct cell–motif inner products 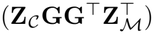 incur unidentifiable metric distortion **GG**^*⊤*^ while bypassing the accessible peaks through which TFs act.

To address these limitations, we present scPRIME (single-cell Path-based Regulatory Inference and Multi-entity Embedding), a heterogeneous graph method designed specifically for scATAC-seq data. scPRIME models cells, peaks and TF motifs in a heterogeneous regulatory graph with observed accessibility and motif annotation edges. Cell–motif relations are not observed; scPRIME infers them as cell–peak–motif paths on this graph, so that every inferred regulator is tied to the accessible peaks that support it. Our contributions are as follows:

- We formulate scATAC-seq analysis on a heterogeneous regulatory graph connecting cells, peaks and TF motifs, so that cell representations, the TF regulators of cell types and single-cell TF activities are obtained from one model.
- We resolve the contravariant gauge ambiguity of multi-entity bilinear graphs by combining an adaptive hard-negative embedding module and gauge-invariant SVD cell canonicalization with a path-based regulatory inference module that composes observed cell–peak and peak–motif relations along accessible peaks.
- On ten scATAC-seq datasets and eight competing methods, scPRIME achieves the best overall clustering performance, has low runtime and memory cost and supports batch correction. It recovers the canonical regulators and ChIP-seq-supported enhancers of human hematopoietic cell types, yields TF activities that agree most closely with paired RNA expression in the developing human cortex and dissects cell-type-specific cis-regulatory circuits linking TFs, peaks and target genes.
- Ablation studies on human hematopoiesis show that removing the peak–motif relation from the embedding reduces ARI from 0.711 to 0.554, removing the adaptive negative sampling module reduces ARI to 0.496, and replacing path inference by direct cell–motif similarity reduces nDCG@10 from 0.857 to 0.695. Transferring our path inference to the SIMBA embedding raises its nDCG@10 from 0.678 to 0.824, compared with 0.854 for scPRIME on the same shared peaks.

## 2 Methods

### 2.1 Overview

scPRIME takes as input a cell-by-peak accessibility matrix and the TF motif annotation of each peak (Fig. 1a). It builds a heterogeneous graph with three types of entities, namely cells, peaks and TF motifs, and two types of observed relations: a cell–peak relation indicates that a peak is accessible in a cell, and a peak–motif relation indicates that the peak sequence contains a binding motif of a given TF. The adaptive negative sampling module embeds all entities into a shared latent space, and the path-based regulatory inference module infers the unobserved cell–motif relations from cell–peak–motif paths scored with these embeddings (Fig. 1b). Cell embeddings are used for visualization, clustering and batch correction, and the inferred cell–motif relations are used to identify the TF regulators of each cell type, the peaks that support them and the TF activity of each cell (Fig. 1c).

**Figure 1.**
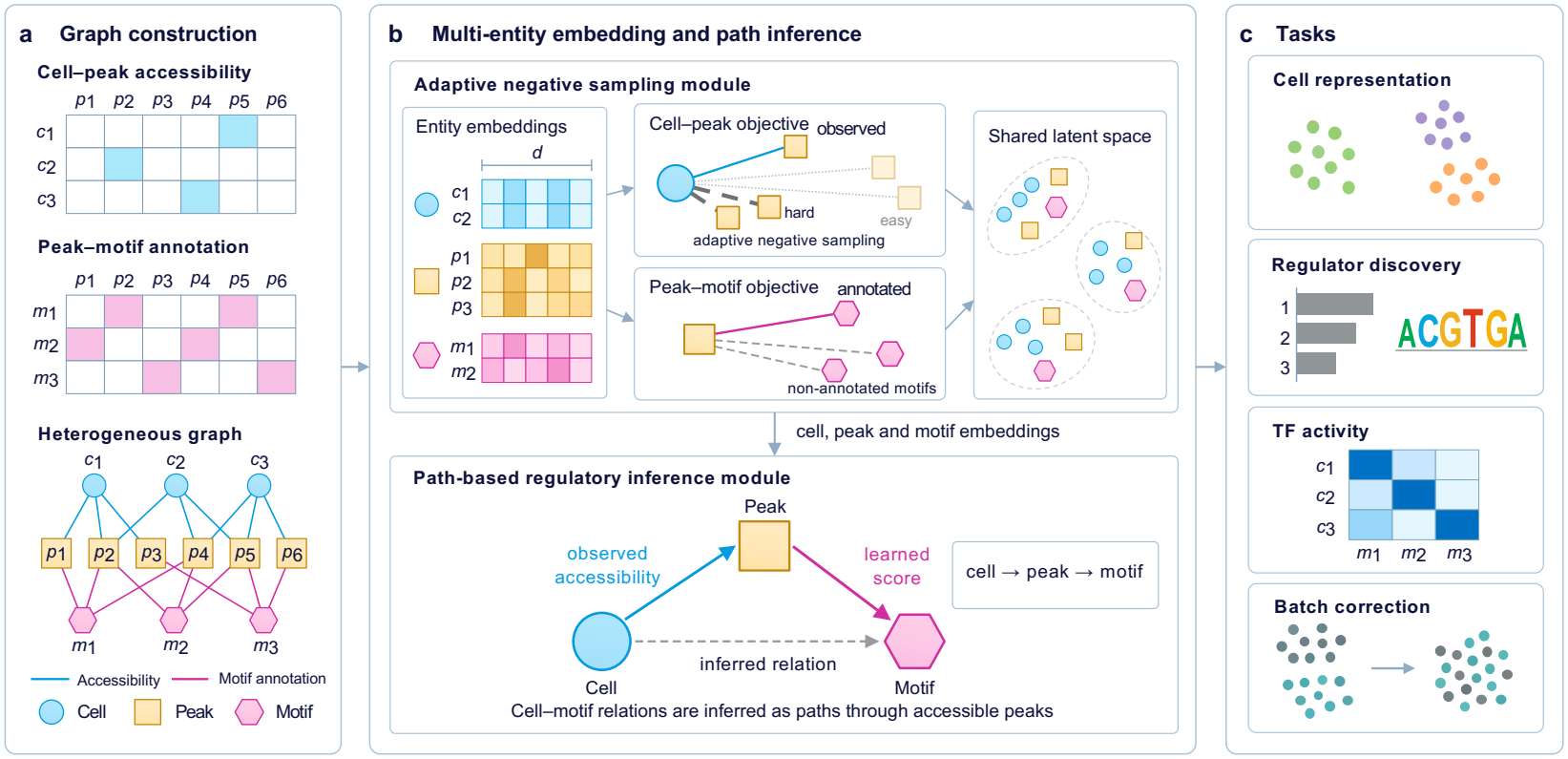
Overview of scPRIME. **a**, The cell-by-peak accessibility matrix and the motif annotation of peaks are combined into a heterogeneous graph with three types of entities and two types of relations. **b**, The adaptive negative sampling module embeds cells, peaks and motifs into a shared latent space with separate objectives for the two edge types and adaptively sampled negatives; the path-based regulatory inference module infers the unobserved cell–motif relation by composing the observed cell–peak and peak–motif relations along paths through accessible peaks. **c**, Downstream tasks.

### 2.2 Heterogeneous regulatory graph

Given a binarized accessibility matrix 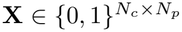 and a collection of TF motifs, scPRIME constructs a graph *G* = (*V, ℰ*) with entities *V* = *C ∪ P ∪ ℳ*, where *C, P* and *ℳ* denote cells, peaks and TF motifs. A cell–peak edge (*c, p*) *∈ ℰ*_CP_ is added when *X*_*cp*_ = 1, and a peak–motif edge (*p, m*) *∈ ℰ*_PM_ (*A*_*pm*_ = 1, and *A*_*pm*_ = 0 otherwise) is added when the sequence of peak *p* contains a match to motif *m*. Motif matches were obtained by scanning peak sequences against JASPAR2020, or the human CIS-BP collection for the cortex dataset, with motifmatchr [13–15].

### 2.3 Adaptive negative sampling module

Each entity *v* is represented by an embedding **z**_*v*_ *∈* ℝ^*d*^. Cell–peak and peak–motif pairs are scored by inner products, 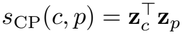 and 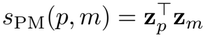. Each mini-batch samples observed edges of both relation types. Every sampled cell–peak edge is contrasted in both directions, with negative peaks for the cell and negative cells for the peak:

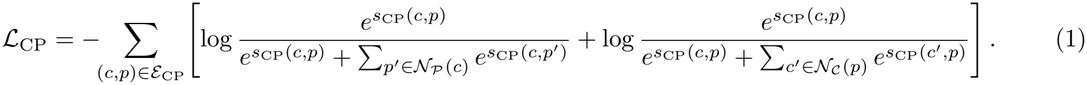

Following negative sampling in embedding models [16, 17], negative peaks for a cell are the peaks of the other edges in the same mini-batch and additionally sampled peaks, excluding peaks accessible in that cell, and negative cells for a peak are the cells of the other edges in the mini-batch and additionally sampled cells. Every sampled peak–motif edge is contrasted with all motifs not annotated to the peak, *ℳ*(*p*) being the set of annotated motifs:

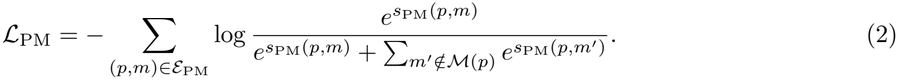

With a vocabulary of a few hundred motifs, all non-annotated motifs are used as negatives, and the softmax places more weight on hard negatives. Peaks, in contrast, are far more numerous, and most uniformly sampled peaks are trivially distinguished from observed peaks in sparse data. Negative peaks for each cell are instead drawn adaptively [18]: *K* candidate peaks are drawn uniformly and *n* negatives are sampled from them with probability *q*(*p*^*′*^ | *c*) *∝* exp*{α s*_CP_(*c, p*^*′*^)*}*, where *α* is a temperature. Because adaptive resampling exponentially amplifies high-scoring candidates, accessible peaks 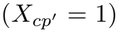 are excluded from *N*_*P*_ (*c*), whereas uniform and in-batch cell negatives *N*_*C*_(*p*) remain unmasked to implicitly down-weight ubiquitous housekeeping peaks (raising clustering ARI from 0.548 under symmetric masking to 0.685; Supplementary Section S2 and Supplementary Table S2). The embeddings minimize *ℒ*_emb_ = *ℒ*_CP_ + *λ*_PM_*ℒ*_PM_; as *ℒ*_emb_ depends only on 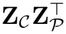 and 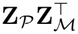(invariant under **Z**_*C*_**G, Z**_*P*_ **G**^*−⊤*^, **Z**_*ℳ*_**G**), scPRIME eliminates gauge distortion **GG**^*⊤*^ via the top-*r* QR-SVD of 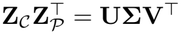 and *l*_2_-normalizes 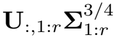row-wise.

#### Batch correction (scPRIME-BC)

When batch labels are provided, scPRIME-BC warm-starts from the trained embeddings, partitions each batch into *K*_p_ = 30 *k*-means prototypes and identifies cosine-weighted cross-batch mutual nearest-neighbor (MNN) cell anchors *A* gated by matched prototypes across the cell-embedding and motif-LSI views [19, 20] (Supplementary Section S2). Fine-tuning for 10 epochs minimizes 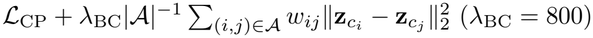 to align batches in the shared space while preserving chromatin-accessibility structure.

### 2.4 Path-based regulatory inference module

Cell–motif relations are never observed in scATAC-seq data, as a TF acts on a cell only through regulatory elements that are accessible in that cell. scPRIME therefore infers the relation between a cell and a motif by composing the two observed relations along cell–peak–motif paths: the cell–peak step is supported by observed accessibility and the peak–motif step by the peak–motif embedding score. Scoring cell–motif relations through paths restricts each relation to peaks accessible in the cell and identifies the peaks that support it.

#### Peak–motif score

Motifs vary widely in genome-wide match frequency, so raw inner products *s*_PM_(*p, m*) are not directly comparable across motifs. For each peak *p*, scPRIME therefore rank-standardizes *s*_PM_(*p, m*) across motifs to obtain the rank-standardized peak–motif embedding score 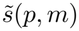.

#### Regulator discovery

For a cell type *t*, the cell–peak step uses the observed accessibility of that cell type: the specificity of peak *p* is 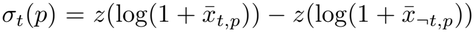, where 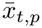 and 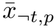 are the mean accessibility of *p* in cell type *t* and in the remaining cells, and *z*(*·*) standardizes across peaks. Aggregating cell-type–peak–motif paths over the *N*_s_ most specific peaks 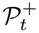 and contrasting them with the *N*_s_ least specific peaks 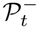 gives the motif score

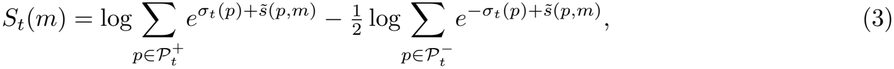

and the score of a motif family is the maximum over its motifs. The peaks in 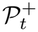 annotated with the motif that contribute most to the first term are reported as supporting peaks.

#### Single-cell TF activity

Unlike population-level discovery (Eq. 3), which compares distinct motif families of different background frequencies, single-cell TF activity evaluates a fixed motif *m* across cells, where motif frequency is constant and unit-normalized cosine similarity cos(**z**_*p*_, **z**_*m*_) removes peak-norm variation while scaling linearly with the number of observed cell–peak edges:

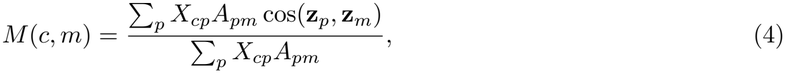

where *A*_*pm*_ *∈ {*0, 1*}* is the binary motif annotation. Activities are transformed to normal scores across cells for each motif.

### 2.5 Experimental setup

We used ten scATAC-seq datasets with reference cell-type labels from previous benchmarks [8, 11], including human hematopoiesis with FACS-defined cell types [21] and the developing human cortex with paired RNA expression [22] (Supplementary Section S1). scPRIME was compared with eight representative methods across all three paradigms—matrix-based methods spanning standard linear/TF-IDF reduction to recent state-of-the-art spectral and graph autoencoders (PCA, ArchR [6], SnapATAC2 [7] and scAGDE [8]), sequence-based methods (chromVAR [9], scBasset [10] and CellSpace [11]) and the heterogeneous graph method SIMBA [12]—each run with its recommended workflow (software versions and parameters in Supplementary Table S6). Cell embeddings were clustered with the Leiden algorithm [23], with the number of clusters matched to the number of reference cell types [24], and evaluated by the adjusted Rand index (ARI), normalized mutual information (NMI) and homogeneity. Motif-family rankings were scored by the normalized discounted cumulative gain (nDCG) [25] and recall against canonical regulator families compiled from the literature before evaluation (Supplementary Table S1). TF activities were compared with RNA expression by Spearman correlation across cell types and across RNA-defined metacells. scPRIME was implemented in PyTorch [26] with *d* = 50, *r* = 32, *λ*_PM_ = 0.1, *K* = 200, *n* = 50, *α* = 3 and *N*_s_ = 1,500 (Supplementary Section S2).

## 3 Results

### 3.1 scPRIME learns accurate cell representations

Across the ten datasets, scPRIME achieved the highest mean ARI (0.777), NMI (0.818) and homogeneity (0.800), and the highest average over the three metrics (0.798), followed by SnapATAC2 (0.781) and scAGDE (0.748) (Fig. 2a and Supplementary Fig. S1). In ARI, scPRIME ranked first or second on seven of the ten datasets, including first on the hematopoiesis and cortex datasets (Fig. 2b).

**Figure 2.**
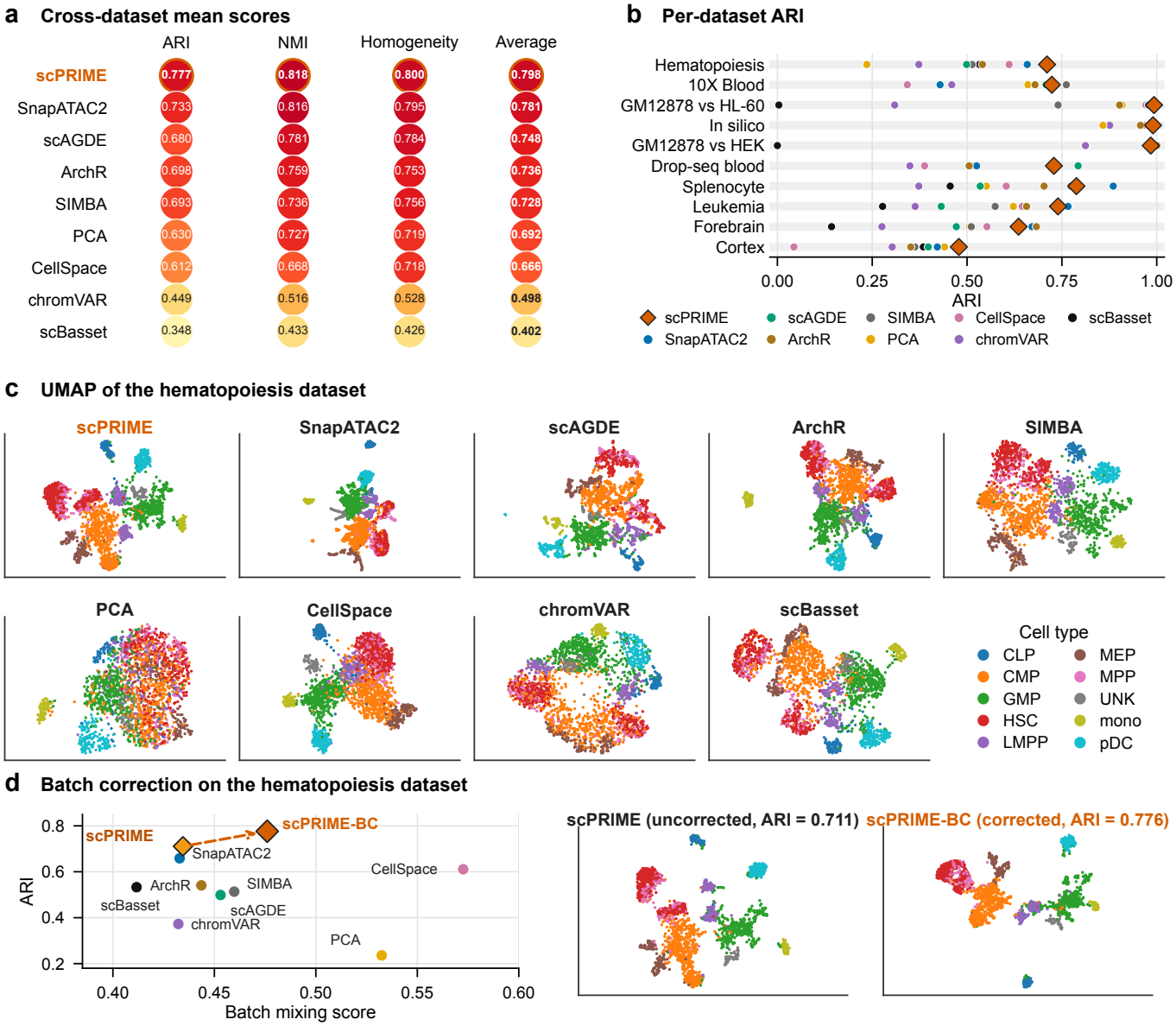
Cell representation and batch correction benchmark across scATAC-seq datasets. **a**, Mean ARI, NMI and homogeneity of each method across ten scATAC-seq datasets; *Average* is the mean of the three metrics; scBasset results were available for eight datasets. **b**, ARI of each method on each dataset. **c**, UMAP visualizations of scPRIME and eight baseline embeddings of the human hematopoiesis dataset (2,034 cells), colored by FACS-defined cell type. **d**, Batch-mixing score against cell-clustering ARI across all methods (left) and UMAP visualizations of uncorrected scPRIME and batch-corrected scPRIME-BC embeddings colored by cell type (right) on the hematopoiesis dataset with donor effects.

On the hematopoiesis dataset, scPRIME achieved an ARI of 0.711 (0.700 *±* 0.013 across ten random seeds; Supplementary Fig. S4), compared with 0.659 for the second-best method, SnapATAC2 (Fig. 2b). Its embedding separated CLP, pDC and monocyte cells into isolated clusters and placed the myeloid progenitors CMP and GMP in distinct regions, whereas several baselines, including PCA, ArchR, scAGDE, CellSpace and chromVAR, showed substantial overlap among CMP, GMP and LMPP cells (Fig. 2c). The cluster–reference contingency matrices confirmed that most scPRIME clusters corresponded to a single reference population (Supplementary Fig. S2). Beyond discrete partitions, HSC-rooted diffusion pseudotime [27] and 15-nearest-neighbor lineage-tree analysis showed that scPRIME best preserved continuous hematopoietic differentiation topology across erythroid, myeloid and lymphoid branches, achieving the highest single-cell pseudotime correlation with canonical hierarchy depth (*ρ* = 0.865 vs 0.811 for SnapATAC2 and PCA and 0.747 for ArchR; stage-median *ρ* = 0.953) and the highest cross-stage developmental-tree transition fidelity (96.4%; Supplementary Table S5), while maintaining top-tier accuracy and linear scaling on larger immune cohorts including 10X Blood [3] and Drop-seq blood up to 20,000 cells (Fig. 2b and Supplementary Fig. S5).

Removing the peak–motif relation from the embedding reduced the ARI on the hematopoiesis dataset from 0.711 to 0.554, and removing the adaptive negative sampling module reduced it to 0.496 (Supplementary Fig. S3, S7b and Supplementary Table S2). Across random seeds, the standard deviation of ARI was at most 0.013, and every hematopoiesis run exceeded the ARI of the second-best method (Supplementary Fig. S4). The runtime of scPRIME grew in proportion to the number of cells, from 2 min at 2,000 cells to 21 min at 20,000 cells, and it trained faster than SIMBA, CellSpace, chromVAR and scBasset and used less than half the peak memory of SIMBA (Supplementary Fig. S5 and S7c,d). An optional alignment step, scPRIME-BC, corrected donor batch effects in the same embedding space on the hematopoiesis dataset, improving the batch-mixing score from 0.435 to 0.476 while raising ARI from 0.711 to 0.776 (ranked first in ARI across all methods) and consolidating donor-split MEP, LMPP and HSC/MPP subclusters into unified populations (Fig. 2d).

### 3.2 scPRIME identifies the TF regulators of cell types

Hematopoiesis is one of the best-characterized differentiation systems, which makes it a well-established reference for regulator discovery. We compared scPRIME with chromVAR, CellSpace, SIMBA and scBasset, all of which produce motif scores that can be ranked for each cell type. For each method and cell type, we ranked the 14 motif families of the hematopoietic regulator panel (Supplementary Table S1) and compared the ranking with the canonical families of that cell type. scPRIME ranked a canonical regulator family first for all nine cell types, achieving an nDCG@1 of 1.000, compared with 0.889 for the best baselines, chromVAR and CellSpace (Fig. 3a). Each baseline missed the top-ranked family in at least one cell type, frequently ranking motifs with high genome-wide background frequencies first instead: CellSpace ranked KLF (matching 38% of all peaks) first in monocytes, chromVAR ranked NFE (16%) first in HSC, scBasset ranked HOX (33%) and KLF (38%) first in MEP and CLP, and SIMBA ranked SPI/ETS (18%) or MEIS (19%) first in HSC, MPP, LMPP and pDC (Fig. 3d). scPRIME also achieved the highest nDCG@3 (0.797), nDCG@5 (0.798), nDCG@10 (0.857, or 0.859 *±* 0.008 across five random seeds with all five runs achieving 9/9 top-1, compared with 0.828 for CellSpace) and recall@5 (0.759 vs 0.722) (Fig. 3a and Supplementary Fig. S3), and was the only method that combined the best cell representation with the best regulator ranking (Supplementary Fig. S7a).

**Figure 3.**
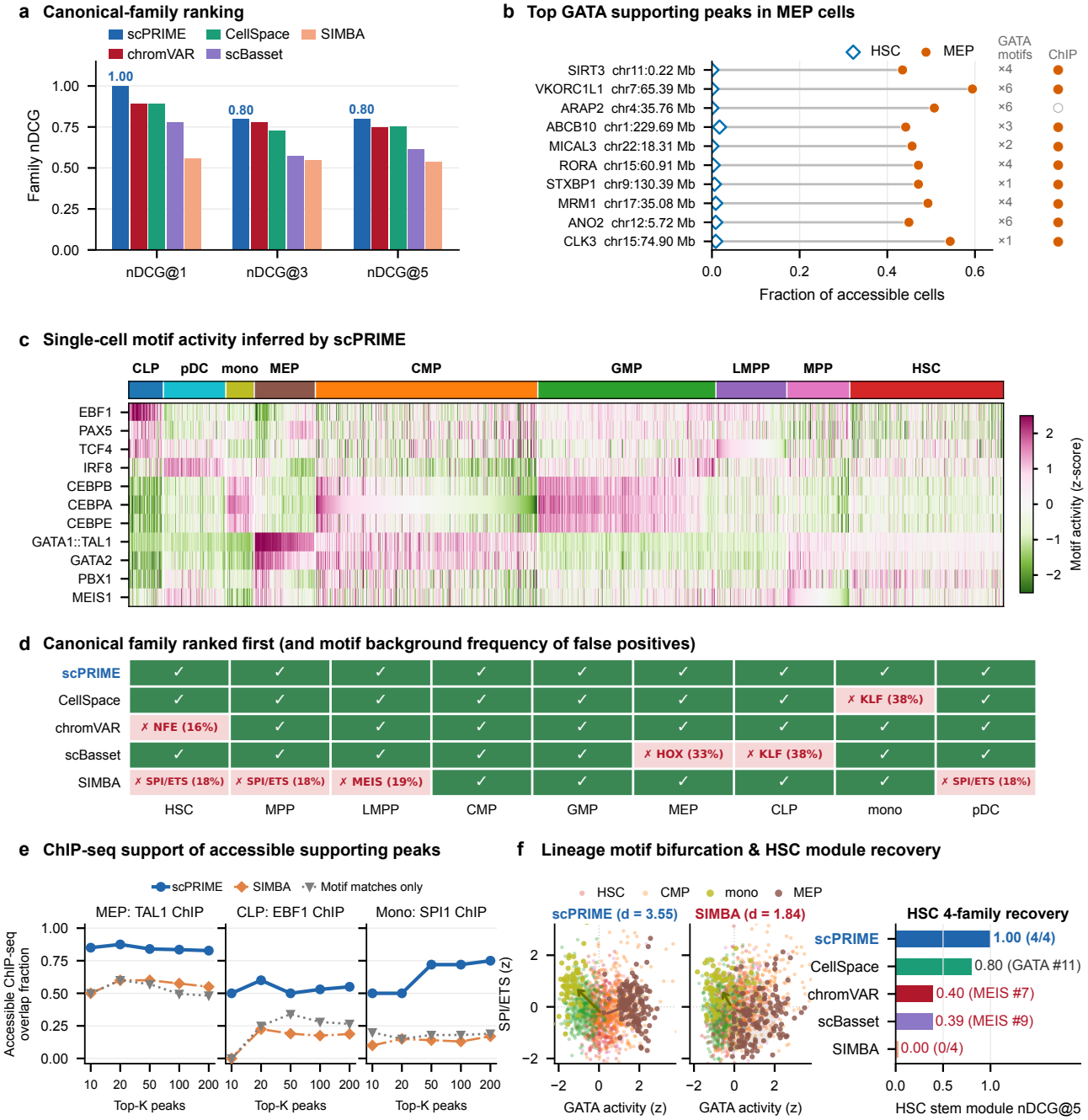
Regulator discovery and ChIP-seq support in human hematopoiesis. **a**, nDCG@1, nDCG@3 and nDCG@5 of canonical regulator families across nine cell types. **b**, Top ten GATA supporting peaks in MEP cells, showing accessible cell fractions in MEP (filled vermilion circles) and HSC (open blue diamonds), GATA motif counts and K562 GATA1/TAL1 ChIP-seq overlap (filled circles). **c**, Single-cell motif activities *M* (*c, m*) for 11 lineage-associated TF motifs across all nine FACS-defined cell types (1,974 cells). **d**, Top-1 regulator call across the nine cell types; missed calls show the false-positive family ranked first and its genome-wide motif frequency. **e**, Fraction of top *K* supporting peaks (*K* = 10, 20, 50, 100, 200) that are both accessible in the target cell type and bound in ENCODE ChIP-seq (TAL1 in MEP, EBF1 in CLP and SPI1 in monocytes; GATA1 in Supplementary Fig. S6). **f**, Single-cell erythroid–myeloid motif bifurcation comparing scPRIME (*d* = 3.55) with SIMBA (*d* = 1.84, collapsed; left) and recovery of the four canonical stem regulator families (*MEIS, GATA, HOX* and *RUNX*) in HSCs measured by nDCG@5 (right).

The ranking depends on inferring cell–motif relations through peaks. Scoring motifs by the direct similarity between the mean cell embedding of each cell type and the motif embeddings, as in SIMBA feature queries, reduced nDCG@1 from 1.000 to 0.667 (6/9 top-1) and nDCG@10 from 0.857 to 0.695 on the same embedding, matching native SIMBA (0.693 and 5/9 top-1; Table 1 and Supplementary Fig. S3). With the same read-out, replacing the peak–motif embedding score by the binary annotation lowered nDCG@3 from 0.797 to 0.764, nDCG@5 from 0.798 to 0.752 and nDCG@10 from 0.857 to 0.841 on the 14 pre-selected families (Table 1). When evaluated without pre-selection across the entire 609-motif JASPAR2020 repertoire (192 motif families), scPRIME still ranked a canonical family first in all nine cell types across all ten random seeds (nDCG@1 = 1.000 *±* 0.000, nDCG@10 = 0.669, recall@10 = 0.611), substantially outperforming rank-standardized binary annotation on the same path read-out (6*/*9 top-1, nDCG@1 = 0.667, nDCG@10 = 0.458, recall@10 = 0.435) and direct cell–motif similarity (3*/*9 top-1, nDCG@10 = 0.265; Supplementary Table S3). Static annotation also provides neither a cell embedding (removing *ℒ*_PM_ lowers ARI from 0.711 to 0.554) nor single-cell peak weights, and these canonical regulators were established by prior genetic and ChIP-seq studies rather than discovered by chromVAR (any motif-accessibility bias in Buenrostro et al. [21] would favor chromVAR, which misses HSC top-1; Supplementary Section S2). The path inference is not tied to the scPRIME embedding: applied to the peak and motif embeddings of SIMBA, it raised the nDCG@10 of SIMBA from 0.678 to 0.824 (top-1 in eight of nine cell types), whereas scPRIME reached 0.854 (top-1 in all nine cell types) on the same shared peaks (Table 1).

**Table 1.**
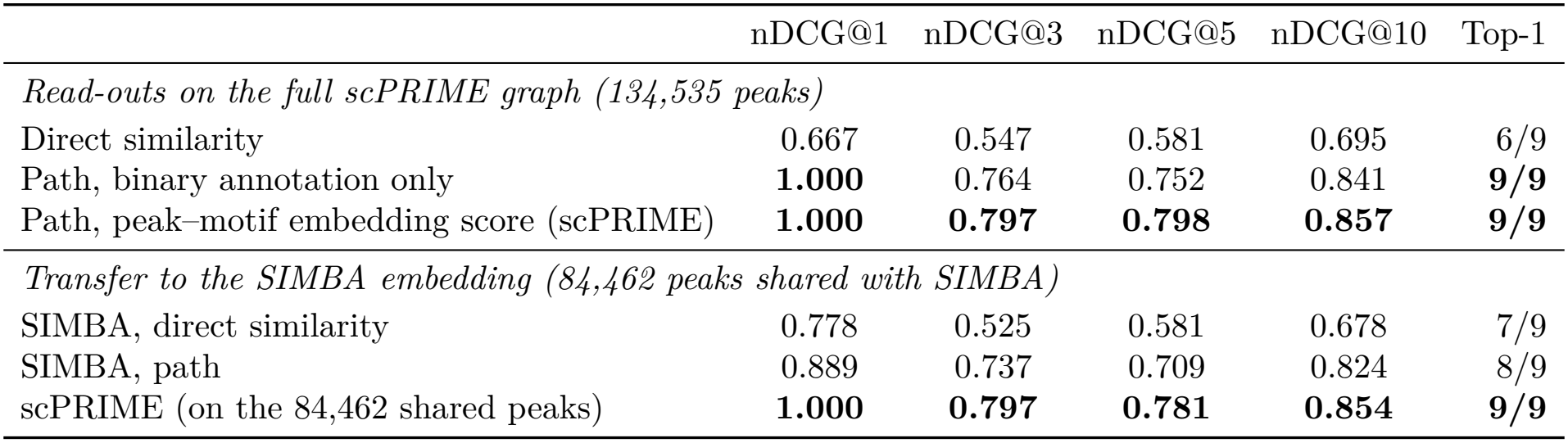
Read-out ablation and transfer of path inference in human hematopoiesis. Top, read-outs on the full scPRIME graph (134,535 peaks); the two path rows share Eq. (3) and differ only in the peak–motif score (*A*_*pm*_ vs 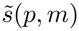). Bottom, transfer of path inference to SIMBA on the 84,462 shared peaks (native SIMBA achieves 0.693 nDCG@10 and 5/9 top-1 in Fig. 3a,d). Best values per block in bold.

The supporting peaks returned by scPRIME were bound by the queried TFs and specific to the queried lineage: for the GATA family in MEP cells, all 50 top-ranked supporting peaks were more accessible in MEP than in HSC cells (median accessibility difference 0.41), and 19 of the top 20 (95%) and 46 of the top 50 (92%) overlapped GATA1 or TAL1 ChIP-seq peaks in erythroid K562 cells (Fig. 3b). Even within motif-matched candidate peaks—where binary annotation *A*_*pm*_ = 1 is identical for every peak and binary scoring reduces to accessibility specificity *σ*_*t*_(*p*) alone—adding the learned peak–motif score raised top-10/20 ENCODE ChIP-seq precision by 5.0–15.0 percentage points across MEP–TAL1 (85.0%*/*92.5% vs 70.0%*/*82.5%), MEP–GATA1 (50.0%*/*57.5% vs 40.0%*/*45.0%) and CLP–EBF1 (45.0%*/*65.0% vs 40.0%*/*55.0%; Supplementary Table S4). When evaluating functional enhancers that are both accessible in the target cell type and bound in ENCODE ChIP-seq across *K* = 10 to 200 top peaks, scPRIME achieved the highest overlap across all four benchmarks: MEP–TAL1 (82.8%–87.5% vs 50.0%–60.0% for SIMBA and 48.3%–60.0% for motif matches), MEP–GATA1 (40.0%–52.5% vs 15.0%–34.0% for SIMBA and 29.0%–36.0% for motif matches), CLP–EBF1 (50.0%–60.0% vs 0.0%–22.5% for SIMBA and 0.0%–34.0% for motif matches) and monocyte–SPI1 (50.0%–75.0% vs 10.0%– 17.0% for SIMBA and 15.0%–20.0% for motif matches) (Fig. 3e and Supplementary Fig. S6). Ranking by static motif match counts or native SIMBA peak–motif similarity selected closed background regions (mean *σ*_*t*_(*p*) of 0.14–0.15 in CLP and 0.05–0.50 in monocytes at top 10, vs 1.48 and 2.12 for scPRIME), reaching 0.0% functional overlap at top 10 in CLP (Fig. 3e). At the single-cell level, the motif activities *M* (*c, m*) inferred by scPRIME resolved the full 9-population hematopoietic hierarchy (Fig. 3c) and cleanly separated the erythroid (GATA^+^ MEP) and myeloid (SPI/ETS^+^ monocyte) trajectories from HSC/CMP progenitors (*d* = 3.55, ranked #1 vs scBasset 3.49, chromVAR 3.15, CellSpace 2.69, SIMBA 1.84, unweighted binary motif-peak fraction 2.97, motif-count density 1.96 and 0.00 when setting cos(**z**_*p*_, **z**_*m*_) *≡* 1 in Eq. (4); Fig. 3f, Supplementary Fig. S8 and Supplementary Table S4). Moreover, in multipotent HSCs governed by four canonical stem families (*MEIS, GATA, HOX* and *RUNX*), scPRIME recovered all four families in the top four ranks (#1–#4, nDCG@5 = 1.00), whereas CellSpace dropped *GATA* to #11 (0.80), chromVAR and scBasset dropped *MEIS* to #7 and #9 (0.40 and 0.39), and SIMBA placed none in the top five (0.00; Fig. 3f).

### 3.3 scPRIME infers TF activities consistent with paired RNA expression

If the inferred cell–motif relations capture TF activity, the activity of a TF should vary across cells in the same way as its expression. We applied scPRIME to a multiome dataset of the developing human cortex (8,519 cells across 13 cell types), using only the accessibility data for training. In the scPRIME embedding, cells of the same type formed coherent groups, with radial glia and cycling progenitors placed next to their neuronal progeny along the corticogenesis trajectory (Fig. 4a).

**Figure 4.**
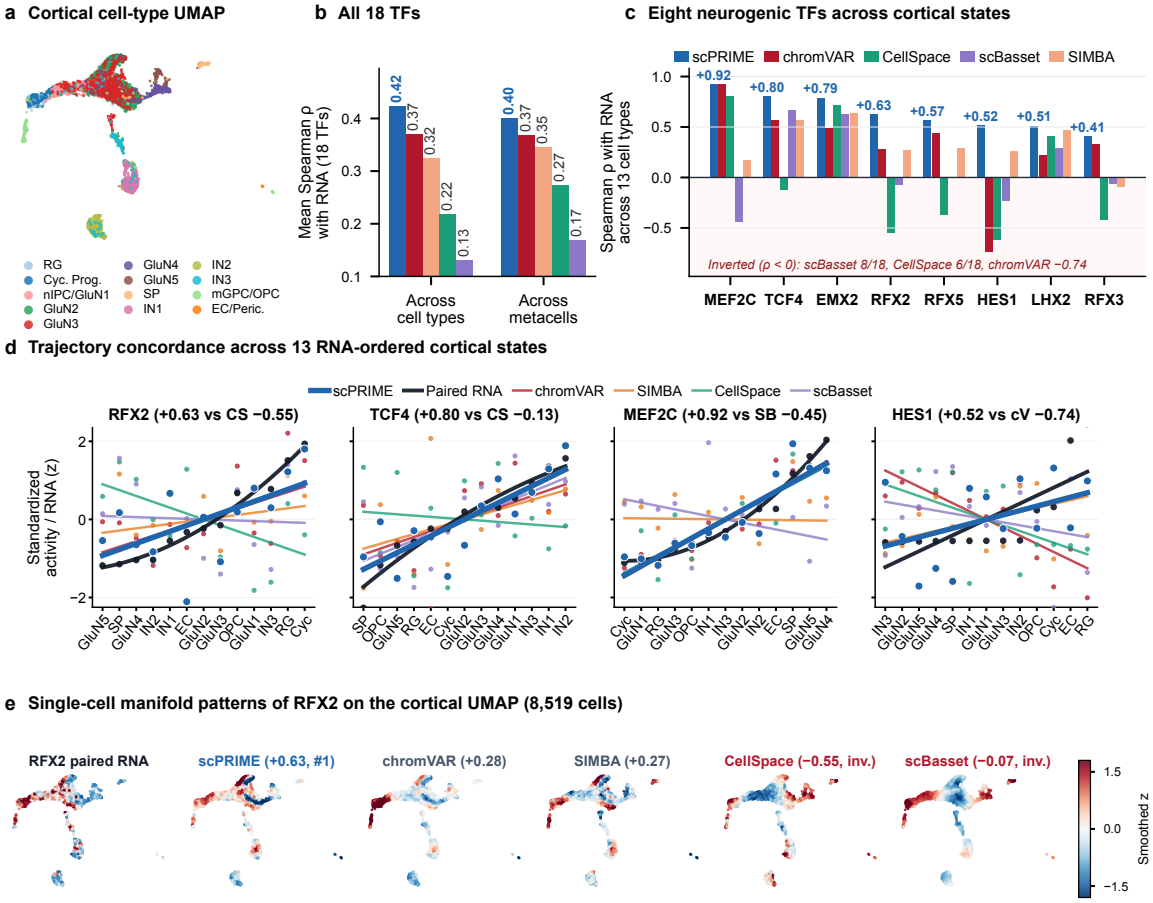
Concordance of inferred TF activity with paired RNA expression in the developing human cortex. **a**, UMAP of scPRIME embeddings of cortical cells (8,519 cells across 13 cell types). **b**, Mean Spearman correlation between inferred TF activity and paired RNA expression across all 18 evaluated TFs (across 13 cell types and across 50 RNA-defined metacells). **c**, Cell-type Spearman correlation across eight neurogenic TFs (*MEF2C, TCF4, EMX2, RFX2, RFX5, HES1, LHX2* and *RFX3*); shaded region indicates negative correlation (*ρ <* 0, including scBasset on 8/18 TFs, CellSpace on 6/18 TFs, chromVAR on *HES1* at *−*0.74 and SIMBA on *RFX3* at *−*0.09; cV, chromVAR; SI, SIMBA; CS, CellSpace; SB, scBasset). **d**, Standardized activity trajectories of all five methods against paired RNA expression across the 13 RNA-ordered cortical states for *RFX2, TCF4, MEF2C* and *HES1*. **e**, Single-cell UMAPs (8,519 cells) colored by kNN-smoothed paired *RFX2* expression and inferred *RFX2* activity across all five methods.

We compared scPRIME with chromVAR, SIMBA, CellSpace and scBasset using the same TF-to-motif mapping, the same 8,519 cells and 18 TFs. scPRIME achieved the highest mean Spearman correlation with RNA expression both across cell types and across 50 RNA-defined metacells (0.423 and 0.401), outperforming chromVAR run on the identical registered binary motif annotation *A*_*pm*_ without learned embeddings (0.370 and 0.368; Supplementary Table S4), SIMBA (0.324 and 0.345), CellSpace (0.219 and 0.274) and scBasset (0.130 and 0.168), and achieved *ρ ≥* 0.40 on 13/18 TFs vs 11/18 for chromVAR, 9/18 for SIMBA and 8/18 for CellSpace and scBasset (Fig. 4b). Across all 18 TFs, scBasset and CellSpace yielded negative correlations (*ρ <* 0) on 8/18 and 6/18 TFs, while chromVAR and SIMBA also inverted on key regulators such as *HES1* (*ρ* = *−*0.74) and *RFX3* (*ρ* = *−*0.09). Across eight representative neurogenic TFs—*MEF2C* (+0.92, tied with chromVAR, vs SIMBA +0.18 and scBasset *−*0.45), *TCF4* (+0.80 vs CellSpace *−*0.13), *EMX2* (+0.79 vs chromVAR +0.49), *RFX2* (+0.63 vs CellSpace *−*0.55), *RFX5* (+0.57 vs CellSpace *−*0.37), *HES1* (+0.52 vs chromVAR *−*0.74 and CellSpace *−*0.62), *LHX2* (+0.51 vs chromVAR +0.22) and *RFX3* (+0.41 vs CellSpace *−*0.42 and SIMBA *−*0.09)—scPRIME ranked first or tied for first across all eight TFs (Fig. 4c). Standardized trajectories showed that scPRIME tracked the paired mRNA trend across the 13 RNA-ordered cortical states, whereas chromVAR and CellSpace changed in the opposite direction on *HES1* (*−*0.74 and *−*0.62), scBasset inverted (*−*0.45) and SIMBA changed little (+0.18) on *MEF2C*, and CellSpace inverted on *RFX2* (*−*0.55) and *TCF4* (*−*0.13) (Fig. 4d). On the single-cell UMAP across all five methods, scPRIME matched the neuronal enrichment of *RFX2, MEF2C* and *TCF4* and the progenitor enrichment of *EMX2* and *HES1*, whereas every baseline showed a reversed or weak pattern for at least one of these TFs (Fig. 4e and Supplementary Fig. S9).

### 3.4 scPRIME dissects cell-type-specific cis-regulatory circuits linking TFs, peaks and target genes

Reconstructing a putative cis-regulatory circuit (*TF Motif →Supporting Peak→Target Gene*) requires both accurate master TF activity at the motif level and cis-element attribution correlated with target transcription at the peak level. Matrix- and sequence-level summary methods (chromVAR, CellSpace and scBasset) are limited at both levels: they provide no ranking at the peak level (N/A) and each underestimates or inverts motif-level activity on a subset of master cortical TFs (CellSpace inverting on *TCF4* at *−*0.13, *RFX2* at *−*0.55 and *HES1* at *−*0.62; scBasset inverting on *MEF2C* at *−*0.45 and *RFX2* at *−*0.07; chromVAR inverting on *HES1* at *−*0.74 and underestimating *EMX2* at +0.49 and *RFX2* at +0.28; Fig. 4c). Conversely, while SIMBA co-embeds peaks and motifs, its inner products give weak motif-level activity on key factors (*MEF2C* +0.18) and rank candidate regulatory elements much lower among motif-annotated peaks (Fig. 5c). Across all 18 TFs on the full 311,662-peak universe (50 metacells, *±*250 kb TSS window, *ρ ≥* 0.30 and FDR *<* 0.05), scPRIME linked the highest fraction of top-50 supporting peaks to paired target-gene expression (55.1%–61.0% vs 52.0%–60.1% for binary-annotation specificity *σ*_*t*_(*p*) alone and 40.2% for motif counts, reaching 60.0% and 58.0% vs 44.0% on *NEUROD2* and *NEUROG2* ; Supplementary Table S4).

**Figure 5.**
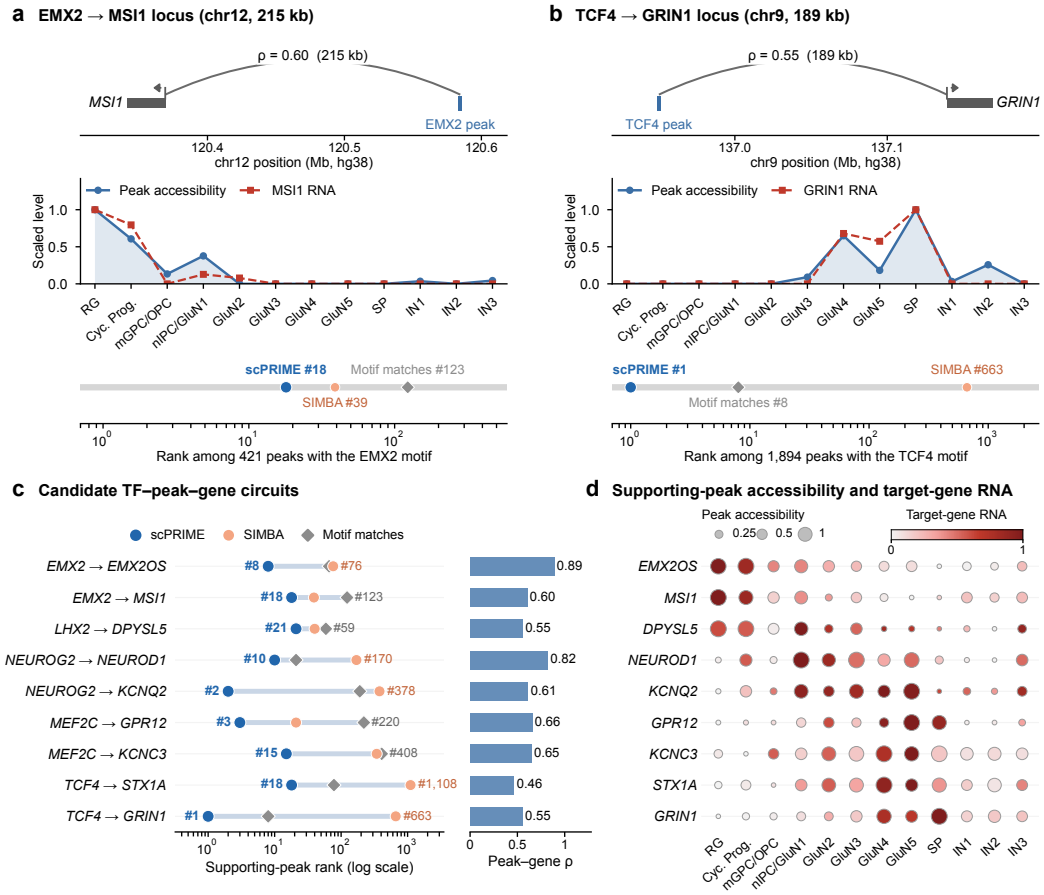
Dissection of cell-type-specific cis-regulatory circuits in the developing human cortex. **a,b**, Loci of the distal enhancers *EMX2 →MSI1* in radial glia (**a**, 215 kb) and *TCF4 →GRIN1* in maturing neurons (**b**, 189 kb). Top, genome track with the supporting peak, target gene and Spearman correlation across 50 metacells; middle, peak accessibility and gene RNA across the 12 neural cortical states, standardized across states with below-average values set to zero and scaled to 0–1; bottom, peak rank among motif-annotated peaks (chromVAR, CellSpace and scBasset do not rank peaks). **c**, Nine candidate neurodevelopmental and synaptic circuits ordered from progenitors to maturing neurons, showing supporting-peak rank under scPRIME, SIMBA and motif matches, and peak–gene correlation across 50 metacells. **d**, Supporting-peak accessibility (circle size) and target-gene RNA (color) across the 12 neural cortical states, scaled per circuit.

From the top-50 supporting peaks of the highest RNA-concordant neurogenic TFs across radial glia, intermediate progenitors and maturing neurons, we systematically selected nine FDR *<* 0.05 circuits at established neurodevelopmental and synaptic loci (Supplementary Section S2), where chromVAR, CellSpace and scBasset gave no peak ranking (N/A) and SIMBA, binary specificity *σ*_*t*_(*p*) and motif counts ranked the same elements much lower. In radial glia, scPRIME ranked a distal enhancer 215 kb from the *MSI1* TSS (chr12:120,584,361-120,584,861) at **#18** of 421 EMX2-annotated peaks (*ρ* = +0.60, FDR = 1.0 *×* 10^*−*4^; vs SIMBA #39, *σ*_*t*_(*p*) #43 and motif matches #123; Fig. 5a). In maturing neurons, scPRIME ranked a distal enhancer 189 kb upstream of *GRIN1* (chr9:136,949,903-136,950,403), encoding the essential GluN1 NMDA receptor subunit, at **#1** of 1,894 TCF4-annotated peaks (*ρ* = +0.55, FDR = 6.3 *×* 10^*−*4^; vs motif matches #8, SIMBA #663 and *σ*_*t*_(*p*) #819; Fig. 5b). Consistently across the remaining seven circuits—*EMX2 →EMX2OS* (#8 vs motif matches #66, *σ*_*t*_(*p*) #74, SIMBA #76), *LHX2 →DPYSL5* (#21 vs #59, #40), *NEUROG2 →NEUROD1* (#10 vs #21, *σ*_*t*_(*p*) #183, SIMBA #170), *NEUROG2 →KCNQ2* (#2 vs #191, *σ*_*t*_(*p*) #418, SIMBA #378), *MEF2C →GPR12* (#3 vs #220, #21), *MEF2C →KCNC3* (#15 vs #408, *σ*_*t*_(*p*) #138, SIMBA #343) and *TCF4 →STX1A* (#18 vs #78, #1,108)—scPRIME placed the RNA-linked elements near the top of the candidate pool across corticogenesis, prioritizing candidate cis-regulatory circuits for targeted functional perturbation [28] (Fig. 5c,d).

## 4 Discussion

We presented scPRIME, a heterogeneous graph method modeling scATAC-seq data across cells, peaks and TF motifs. Across ten datasets and eight competing methods, it achieved the best overall clustering accuracy with low runtime and memory cost and built-in batch correction. By resolving contravariant gauge ambiguity and inferring cell–motif relations along paths through accessible peaks rather than shared-space distances, scPRIME recovered canonical regulators across all nine hematopoietic cell types (9/9 vs 6/9 for direct similarity), prioritized ENCODE ChIP-seq-bound enhancers, inferred TF activities matching paired RNA expression and prioritized putative cortical cis-regulatory circuits for targeted perturbation. Future work can extend this graph with 3D chromatin contacts [28, 29], ChIP-seq binding, perturbation readouts, atlas-scale pretraining [30] and multiome gene entities [31].

## Code availability

The scPRIME package is available at https://github.com/XizeDu-cn/scPRIME.

## Acknowledgements

This work is supported in part by the National Natural Science Foundation of China (No. 62332020). This work was carried out in part using computing resources at the High Performance Computing Center of Central South University.

