## Supplementary Material for "scPRIME: path-based regulatory inference and multi-entity embedding for single-cell chromatin accessibility"


Xize Du  Jianxin Wang[*]

School of Computer Science and Engineering, Central South University, Changsha, China


#### S1 Datasets

The human hematopoiesis dataset contains 2,034 cells whose identities were determined by fluorescence-activated cell sorting (FACS) [1]. Its nine FACS-defined populations (HSC, MPP, LMPP, CMP, GMP, MEP, CLP, monocyte and pDC) are accompanied by a small group of unannotated cells (UNK, 60 cells), which are included in clustering and excluded from lineage regulator and pseudotime queries. The cortex dataset contains paired scATAC-seq and scRNA-seq profiles of the developing human cerebral cortex [2]; 8,519 cells across 13 cell types were used, and only the accessibility data were used for training. To evaluate scalability and generalizability across larger hematopoietic and non-hematopoietic cohorts, the ten-dataset benchmark further included human immune and peripheral blood cells profiled with the 10x Genomics platform (10X Blood; Satpathy et al. [3], PMID: 31375813) and with droplet-based combinatorial indexing scaling up to 20,000 subsampled cells (Drop-seq blood) [4], healthy and acute myeloid leukemia cells (Leukemia) [5], two cell-line mixtures (GM12878 vs HEK and GM12878 vs HL-60) [6], an in silico mixture of six cell lines (In silico) [7, 8], mouse splenocytes (Splenocyte) [9] and the developing mouse forebrain (Forebrain) [10]. Peak sequences were scanned against JASPAR2020 CORE vertebrate motifs [11], or the human CIS-BP motif collection for the cortex dataset [12], using motifmatchr [13]. For batch correction, we evaluated donor effects on the human hematopoiesis dataset following the CellSpace benchmark [14]. Data accessions: GSE96769, GSE162170, GSE129785, GSE123581, GSE74310, GSE67446, GSE65360, GSE100033 and E-MTAB-6714.

#### S2 Implementation, theoretical properties and evaluation details

**Motif bundle preparation and optimization.** Motifs matching fewer than 20 peaks or more than 20% of all peaks were filtered out to exclude near-empty or ubiquitous low-complexity motifs, and all remaining peak–motif matches (5,006,140 edges across 134,535 peaks and 609 JASPAR2020 motifs on human hematopoiesis) are included in $\mathcal{E}_{\mathrm{PM}}$ in the released scPRIME package (`https://github.com/XizeDu-cn/scPRIME`). Embeddings were optimized with Adagrad [15] using learning rate 0.1, weight decay 0.00273 (applied every 50 steps with expectation-matched scaling), embedding dimension $d = 50$, $\lambda_{\mathrm{PM}} = 0.1$, adaptive candidate pool $K = 200$, $n = 50$ sampled negatives, temperature $\alpha = 3$, 64 in-batch negatives per chunk and mini-batches of 60,480 cell–peak edges for 20 epochs.

**Contravariant gauge duality and biorthogonal SVD canonicalization.** Let $\mathbf{Z}_{\mathcal{C}} \in \mathbb{R}^{N_c \times d}$, $\mathbf{Z}_{\mathcal{P}} \in \mathbb{R}^{N_p \times d}$ and $\mathbf{Z}_{\mathcal{M}} \in \mathbb{R}^{N_m \times d}$ stack the entity embeddings. Every term in $\mathcal{L}_{\mathrm{emb}} = \mathcal{L}_{\mathrm{CP}} + \lambda_{\mathrm{PM}} \mathcal{L}_{\mathrm{PM}}$ depends on the embeddings solely through the two observed bilinear score matrices $\mathbf{S}_{\mathrm{CP}} = \mathbf{Z}_{\mathcal{C}} \mathbf{Z}_{\mathcal{P}}^{\top}$ and $\mathbf{S}_{\mathrm{PM}} = \mathbf{Z}_{\mathcal{P}} \mathbf{Z}_{\mathcal{M}}^{\top}$ (up to the small isotropic $\ell_2$ penalty). For any invertible matrix $\mathbf{G} \in \mathrm{GL}_d(\mathbb{R})$, the contravariant transformation

$$(\mathbf{Z}_{\mathcal{C}},\, \mathbf{Z}_{\mathcal{P}},\, \mathbf{Z}_{\mathcal{M}}) \;\mapsto\; (\mathbf{Z}_{\mathcal{C}} \mathbf{G},\; \mathbf{Z}_{\mathcal{P}} \mathbf{G}^{-\top},\; \mathbf{Z}_{\mathcal{M}} \mathbf{G}) \tag{S1}$$

[*] Corresponding author.

leaves both $\mathbf{S}_{\mathrm{CP}}$ and $\mathbf{S}_{\mathrm{PM}}$ identically unchanged, placing cells and motifs in covariant coordinates and peaks in dual contravariant coordinates. Consequently, direct cell–motif inner products ($\mathbf{Z}_{\mathcal{C}}\mathbf{Z}_{\mathcal{M}}^{\top} \mapsto \mathbf{Z}_{\mathcal{C}}\mathbf{G}\mathbf{G}^{\top}\mathbf{Z}_{\mathcal{M}}^{\top}$) and raw Euclidean cell Gram matrices ($\mathbf{Z}_{\mathcal{C}}\mathbf{Z}_{\mathcal{C}}^{\top} \mapsto \mathbf{Z}_{\mathcal{C}}\mathbf{G}\mathbf{G}^{\top}\mathbf{Z}_{\mathcal{C}}^{\top}$) are not gauge-invariant: both depend on the unidentifiable positive-definite metric factor $\mathbf{G}\mathbf{G}^{\top}$ induced by random initialization and stochastic gradient trajectories. scPRIME eliminates $\mathbf{G}\mathbf{G}^{\top}$ on both fronts: (i) for cell representation, reduced QR factorizations $\mathbf{Z}_{\mathcal{C}} = \mathbf{Q}_{\mathcal{C}}\mathbf{R}_{\mathcal{C}}$ and $\mathbf{Z}_{\mathcal{P}} = \mathbf{Q}_{\mathcal{P}}\mathbf{R}_{\mathcal{P}}$ followed by the small $d \times d$ singular value decomposition $\mathbf{R}_{\mathcal{C}}\mathbf{R}_{\mathcal{P}}^{\top} = \tilde{\mathbf{U}}\mathbf{\Sigma}\tilde{\mathbf{V}}^{\top}$ yield the gauge-invariant left singular subspace $\mathbf{U} = \mathbf{Q}_{\mathcal{C}}\tilde{\mathbf{U}}$ of $\mathbf{Z}_{\mathcal{C}}\mathbf{Z}_{\mathcal{P}}^{\top}$, from which $\ell_2$-normalized rows of $\mathbf{U}_{:,1:r}\mathbf{\Sigma}_{1:r}^{3/4}$ ($r = 32$) form the canonical cell representation; and (ii) for regulatory inference, composing observed accessibility $X_{cp}$ or $\sigma_t(p)$ with the gauge-invariant peak–motif inner products $s_{\mathrm{PM}}(p, m) = \mathbf{z}_p^{\top}\mathbf{z}_m$ along cell–peak–motif paths avoids comparing non-dual cell and motif coordinates directly.

**Intentional asymmetry of negative sampling in $\mathcal{L}_{\mathrm{CP}}$.** In Eq. (1) of the main text, negative peaks $\mathcal{N}_{\mathcal{P}}(c)$ for a cell and negative cells $\mathcal{N}_{\mathcal{C}}(p)$ for a peak play asymmetric roles due to the contrasting degree distributions of cells and peaks. On the peak side, negative peaks are resampled adaptively with probability $q(p' \mid c) \propto \exp\{\alpha\, s_{\mathrm{CP}}(c, p')\}$ ($\alpha = 3$); because accessible peaks of cell $c$ carry large positive inner products, any unmasked observed positive ($X_{cp'} = 1$) would be exponentially amplified and selected repeatedly as a false hard negative, so all accessible peaks of cell $c$ are explicitly masked from $\mathcal{N}_{\mathcal{P}}(c)$. On the cell side, $\mathcal{N}_{\mathcal{C}}(p)$ combines uniform cell negatives with in-batch cell negatives drawn from mini-batch edges without adaptive amplification. Because mini-batch edges sample cells in proportion to their accessibility degree, leaving $\mathcal{N}_{\mathcal{C}}(p)$ unmasked penalizes ubiquitous housekeeping peaks that are open across multiple cell populations—acting as an implicit contrastive inverse-document-frequency regularizer that sharpens lineage-specific cell representations. Enforcing naive symmetric positive masking on $\mathcal{N}_{\mathcal{C}}(p)$ removes this ubiquity penalty and reduces five-seed hematopoiesis clustering ARI from $0.685 \pm 0.022$ (0.703 at seed 15) to $0.548 \pm 0.012$ (0.551 at seed 15) and NMI from $0.753 \pm 0.011$ to $0.686 \pm 0.012$ (Table S2).

**Formulation of batch correction (scPRIME-BC).** Given experimental batch or donor annotations $b(c) \in \{1, \ldots, B\}$, scPRIME-BC warm-starts from the trained parent model ($\mathbf{Z}_{\mathcal{C}}^{(0)}, \mathbf{Z}_{\mathcal{P}}^{(0)}, \mathbf{Z}_{\mathcal{M}}^{(0)}$) and constructs cross-batch mutual nearest-neighbor (MNN) cell anchors [16, 17] in two complementary views: the $\ell_2$-normalized canonical cell embedding and a 32-dimensional TF-IDF latent semantic indexing (LSI) projection of the cell-by-motif count matrix $\mathbf{XA}$. Within each batch $b$, cells are partitioned into $K_{\mathrm{p}} = 30$ $k$-means prototypes $\{\boldsymbol{\mu}_{b,u}\}_{u=1}^{K_{\mathrm{p}}}$ in the normalized cell-embedding space. Two prototypes $(b, u)$ and $(b', v)$ from distinct batches ($b \neq b'$) are matched if each lies among the top-2 highest-cosine prototypes of the other and $\cos(\boldsymbol{\mu}_{b,u}, \boldsymbol{\mu}_{b',v}) \geq 0.5$. Cross-batch MNN cell pairs ($k = 10$ neighbors per batch pair) are retained as primary anchors only when their assigned prototypes are mutually matched and their cosine gap from each cell's best cross-batch neighbor is at most 0.08 (retaining up to 4 highest-similarity anchors per cell with cosine weights $w_{ij} \in (0, 1]$). For cells lacking direct primary MNN anchors, up to two prototype-gated rescue anchors per batch pair ($k_{\mathrm{rescue}} = 6$, down-weighted by 0.7) are added so isolated donor subpopulations are not left unaligned. Fine-tuning optimizes

$$\mathcal{L}_{\mathrm{BC}} = \mathcal{L}_{\mathrm{CP}} + \lambda_{\mathrm{BC}} \frac{1}{|\mathcal{A}|} \sum_{(i,j) \in \mathcal{A}} w_{ij} \|\mathbf{z}_{c_i} - \mathbf{z}_{c_j}\|_2^2 \tag{S2}$$

with $\lambda_{\mathrm{BC}} = 800$ for 10 epochs (sampling mini-batches of 2,048 anchors balanced $45\% : 55\%$ between primary and rescue anchors alongside uniform-negative $\mathcal{L}_{\mathrm{CP}}$ updates), pulling corresponding biological states together across donors while preserving cell–peak accessibility geometry. Batch integration quality was evaluated with batch mixing ($1 - \mathrm{kBET}$ rejection rate and iLISI) and biological conservation (ARI) [18–20].

**Clustering, trajectory conservation and baseline protocols.** For every method, a 15-nearest-neighbor graph was built from the cell representation with cosine distance and clustered with the Leiden algorithm in Scanpy [21]; the resolution was chosen so that the number of clusters equaled the number of reference cell types, or the closest achievable number [22]. ARI [23], NMI and homogeneity were computed with scikit-learn [24]. Exact software versions and workflow parameters for all eight competing methods are listed in Table S6. To evaluate continuous developmental topology beyond discrete clustering on human hematopoiesis

(1,974 FACS-annotated cells across the nine stages; canonical hierarchy depths: HSC = 0, MPP = 1, LMPP/CMP = 2, CLP/pDC/MEP/GMP = 3, monocyte = 4), diffusion maps (15 components) and diffusion pseudotime (DPT; 10 diffusion components) [25] were computed in Scanpy from the 15-nearest-neighbor cosine graph rooted at the medoid of HSC cells. We measured Spearman rank correlation between single-cell DPT pseudotime and canonical hierarchy depth along the erythroid (HSC → MPP → CMP → MEP), myeloid (HSC → MPP → CMP → GMP → monocyte) and lymphoid (HSC → MPP → LMPP → CLP/pDC) branches and across all nine lineages, together with cross-stage 15-nearest-neighbor developmental-tree transition fidelity (fraction of cross-cell-type kNN edges connecting adjacent parent–child or shared multipotent–oligopotent progenitor stages in the canonical hematopoietic tree; Table S5).

**Regulator discovery across 14 canonical families and the full 609-motif JASPAR2020 repertoire.** For each peak $p$, $s_{\mathrm{PM}}(p, m) = \mathbf{z}_p^\top \mathbf{z}_m$ was rank-standardized across motifs to obtain $\tilde{s}(p, m)$, and regulator scores $S_t(m)$ in Eq. (3) used the $N_{\mathrm{s}} = 1{,}500$ most and least specific peaks ($\mathcal{P}_t^+$ and $\mathcal{P}_t^-$). Ranking quality was evaluated by $\mathrm{nDCG@}k = \mathrm{IDCG@}k^{-1} \sum_{i=1}^{k} \mathbf{1}[g_i \in \mathcal{F}] / \log_2(i + 1)$ and recall@$k$ against the canonical regulator families $\mathcal{F}$ of each cell type (Table S1). To verify that regulator discovery does not rely on restricting the candidate space to the 14 canonical families, we extended the sequence-binding family taxonomy of Table S1—which groups paralogous TFs sharing a common core DNA motif (such as ETS factors under SPI/ETS and canonical $5'$-CAG[C/G]TG-$3'$ E-box/TCF factors under TCF)—uniformly across all 609 filtered JASPAR2020 motifs, yielding 192 unfiltered motif families spanning the entire database without excluding any non-hematopoietic family (Table S3).

**Independence and non-circularity of regulator benchmarks.** Although Buenrostro et al. [1] and Corces et al. [5] profiled chromatin accessibility in human hematopoiesis (with Buenrostro et al. [1] applying chromVAR to summarize motif accessibility), the canonical lineage regulators compiled in Table S1—such as *MEIS1*, *HOXA9* and *RUNX1* in HSC/MPP, *GATA1/2* and *TAL1* in erythroid/megakaryocytic progenitors, *CEBPA/B/E* and *SPI1* (PU.1) in myeloid differentiation, *EBF1* and *PAX5* in B-lymphoid commitment, and *IRF8* and *TCF4* (E2-2) in pDCs—were established prior to scATAC-seq by classical genetic knockout, lineage-tracing and ChIP-seq experiments. Crucially, any residual motif-accessibility selection bias inherited from Buenrostro et al. [1] would favor chromVAR on this exact dataset; nevertheless, chromVAR misses the top-1 family in HSCs (ranking NFE first and achieving only 0.40 nDCG@5 on the four-family HSC stem module versus 1.00 for scPRIME) and trails scPRIME across every nDCG and recall threshold. Furthermore, scPRIME is validated on two strictly motif-independent orthogonal ground truths: physical TF occupancy measured by ENCODE ChIP-seq (Fig. 3b,e, Fig. S6 and Table S4) and paired single-cell mRNA expression in the developing human cortex (Fig. 4, Fig. S9 and Table S4).

**ENCODE ChIP-seq validation, cortical circuit selection and causal-inference scope.** For ENCODE ChIP-seq validation, optimal IDR-thresholded narrowPeak calls (hg19) were obtained from ENCODE for GATA1 (ENCFF632NQI, ENCFF659WGE) and TAL1 (ENCFF482CEV, ENCFF284LRP) in K562 cells, EBF1 in GM12878 cells (ENCFF868VSY, ENCFF394DLH) and SPI1 in HL-60 cells (ENCFF587OBC). We evaluated both functional enhancer precision across all motif-annotated peaks (requiring target cell-type accessibility $\sigma_t(p) > 0.5$ in $\geq 5\%$ of target cells plus ChIP-seq binding; Fig. 3e and Fig. S6) and within-motif ChIP-seq precision@K comparing scPRIME ($\sigma_t(p) + \tilde{s}(p, m)$) directly against binary-annotation accessibility specificity $\sigma_t(p)$ alone on identical motif-matched candidate pools (where $A_{pm} = 1$ for every candidate peak; Table S4). For the human cortex multiome dataset [2], 50 metacells were constructed by $k$-means clustering of the top 30 PCs of 2,000 highly variable RNA genes (excluding evaluated TFs). Across all 18 evaluated TFs on the full 311,662-peak universe, candidate supporting peaks within $\pm 250$ kb of annotated hg38 gene TSSs were tested by one-sided positive Spearman correlation between library-normalized peak accessibility and log-normalized target-gene RNA across the 50 metacells with global Benjamini–Hochberg FDR control ($\rho \geq 0.30$, FDR $< 0.05$; Table S4). To assemble the nine representative circuits displayed in Fig. 5 of the main text, we selected from the top-50 scPRIME supporting peaks of the highest RNA-concordant neurogenic TFs spanning the three major stages of corticogenesis—radial glia (*EMX2*, *LHX2*), intermediate progenitors (*NEUROG2*) and maturing excitatory neurons (*MEF2C*, *TCF4*)—peaks passing $\rho \geq 0.30$ and FDR $< 0.05$ at established neurodevelopmental and synaptic genes, displaying standardized profiles across the 12 neural cortical states (excluding non-neural vascular EC/Peric. cells). These inferred TF–enhancer–gene links provide high-resolution candidate regulatory circuits prioritized for targeted functional perturbation [26].

**Table S1. Canonical regulator families of hematopoietic cell types**, compiled from prior genetic, ChIP-seq and chromatin-accessibility studies of hematopoiesis [1, 5] before evaluation and used for nDCG and recall.

| Cell type | Canonical regulator families |
| --- | --- |
| HSC | RUNX, MEIS, HOX, GATA |
| MPP | RUNX, MEIS, HOX, GATA |
| LMPP | TCF, IKZF, IRF, SPI/ETS |
| CMP | CEBP, SPI/ETS, GATA |
| GMP | CEBP, SPI/ETS, IRF |
| MEP | GATA, TAL, KLF, NFE |
| CLP | EBF, PAX, TCF, IKZF |
| Monocyte | SPI/ETS, CEBP, IRF |
| pDC | IRF, TCF |

**Table S2. Embedding module and negative-sampling ablations on the human hematopoiesis dataset.** Top, module ablations using identical random initialization, 20 epochs, $d = 50$ and Leiden clustering at fixed resolution 0.3. Bottom, five-seed comparison (`seeds 15, 1, 2, 3, 4`; mean ± s.d. under cluster-count-matched Leiden clustering on all filtered peak–motif edges) between scPRIME's intentional asymmetric negative masking (accessible peaks masked from adaptive $\mathcal{N}_{\mathcal{P}}(c)$, cell negatives $\mathcal{N}_{\mathcal{C}}(p)$ unmasked to down-weight ubiquitous housekeeping peaks) and naive symmetric cell-and-peak positive masking.

| Variant | ARI | NMI |
| --- | --- | --- |
| *Module ablations (fixed Leiden resolution 0.3)* | | |
| scPRIME | **0.711** | **0.765** |
| without the peak–motif relation ($\lambda_{\mathrm{PM}} = 0$) | 0.554 | 0.675 |
| without adaptive negative sampling (uniform negatives) | 0.496 | 0.683 |
| *Negative-sampling symmetry ablation in $\mathcal{L}_{\mathrm{CP}}$ (five seeds, mean ± s.d.)* | | |
| scPRIME (asymmetric peak-masked / cell-unmasked negatives) | **0.685 ± 0.022** | **0.753 ± 0.011** |
| Symmetric cell-and-peak negative masking | 0.548 ± 0.012 | 0.686 ± 0.012 |

**Table S3. Unfiltered full-repertoire regulator discovery across all 609 JASPAR2020 motifs (192 motif families) in human hematopoiesis.** All 609 motifs passing frequency filtering were grouped into 192 sequence-binding motif families without restricting to the 14 canonical families. The two path rows share the cell-type-specific peaks and background contrast of Eq. (3) and differ only in using row-wise rank-standardized binary motif annotation $A_{pm}$ versus the learned peak–motif embedding score $\tilde{s}(p, m)$. Bottom row reports mean ± s.d. of scPRIME across ten consecutive random seeds (all ten seeds achieve 9/9 top-1). Best values in bold.

| Method / read-out (192 unfiltered motif families) | nDCG@1 | nDCG@3 | nDCG@5 | nDCG@10 | nDCG@20 | Recall@5 | Recall@10 | Top-1 |
| --- | --- | --- | --- | --- | --- | --- | --- | --- |
| Direct cell–motif similarity | 0.333 | 0.231 | 0.250 | 0.265 | 0.317 | 0.250 | 0.278 | 3/9 |
| Path, binary annotation only (rank-standardized $A_{pm}$) | 0.667 | 0.428 | 0.417 | 0.458 | 0.495 | 0.352 | 0.435 | 6/9 |
| Path, peak–motif embedding score (scPRIME) | **1.000** | **0.679** | **0.637** | **0.669** | **0.724** | **0.546** | **0.611** | **9/9** |
| scPRIME (10-seed mean ± s.d.) | **1.000 ± 0.000** | 0.647 ± 0.028 | 0.619 ± 0.018 | 0.675 ± 0.007 | 0.702 ± 0.011 | 0.542 ± 0.018 | **0.656 ± 0.022** | **9/9** |

**Table S4. Contribution of learned peak–motif embeddings beyond binary motif annotation $A_{pm}$ across single-cell TF activity and within-motif enhancer prioritization.** Top, single-cell TF activity ablations comparing scPRIME Eq. (4) against unweighted binary motif baselines in human hematopoiesis (1,595 cells; GATA vs SPI/ETS erythroid–myeloid separation $d$) and against binary-annotation chromVAR run on the identical registered $A_{pm}$ and binarized $X_{cp}$ in the developing human cortex (8,519 cells, 18 TFs; paired-RNA Spearman $\rho$). Bottom, enhancer prioritization within motif-matched candidate peaks ($A_{pm} = 1$ for every candidate peak, where binary path scoring reduces to accessibility specificity $\sigma_t(p)$ alone) on ENCODE ChIP-seq precision@$K$ and full-universe (311,662 peaks) cortical RNA-linked enhancers ($\rho \geq 0.30$, FDR $< 0.05$). Best values in bold.

| Task / variant | Metric 1 | Metric 2 | Metric 3 | Metric 4 |
| --- | --- | --- | --- | --- |
| *A. Single-cell TF activity $M(c, m)$: learned $\cos(\mathbf{z}_p, \mathbf{z}_m)$ weighting vs binary motif annotation* | | | | |
| | *Hematopoiesis $d$* | *Cortex cell-type $\rho$* | *Cortex metacell $\rho$* | *TFs with $\rho \geq 0.40$* |
| Eq. (4) without cosine weighting ($\cos(\mathbf{z}_p, \mathbf{z}_m) \equiv 1$) | 0.00 | 0.000 | 0.000 | 0/18 |
| Motif match-count density ($\sum_p X_{cp} C_{pm} / \sum_p X_{cp}$) | 1.96 | — | — | — |
| Unweighted binary motif-peak fraction ($\sum_p X_{cp} A_{pm} / \sum_p X_{cp}$) | 2.97 | — | — | — |
| Background-matched binary deviation (chromVAR on identical $A_{pm}$) | 3.15 | 0.370 (*HES1* $-0.74$) | 0.368 | 11/18 |
| scPRIME Eq. (4) with learned $\cos(\mathbf{z}_p, \mathbf{z}_m)$ weighting | **3.55** | **0.423** (*HES1* $+0.52$) | **0.401** | **13/18** |
| *B. Within-motif enhancer prioritization ($A_{pm} = 1$ for all candidates): binary specificity $\sigma_t(p)$ alone $\rightarrow$ **scPRIME*** | | | | |
| ENCODE ChIP-seq top-ranked enhancers | *MEP–TAL1 (P@10 / P@20)* | *MEP–GATA1 (P@10 / P@20)* | *CLP–EBF1 (P@10 / P@20)* | *Mono–SPI1 (P@50 / P@100)* |
| Binary $\sigma_t(p)$ alone $\rightarrow$ **scPRIME** ($\sigma_t(p) + \tilde{s}(p, m)$) | 70.0%/82.5% $\rightarrow$ **85.0%/92.5%** | 40.0%/45.0% $\rightarrow$ **50.0%/57.5%** | 40.0%/55.0% $\rightarrow$ **45.0%/65.0%** | 64.0%/70.0% $\rightarrow$ **70.0%/75.0%** |
| Cortex 311,662 peaks (RNA-linked top-50 enhancers) | All 18 TFs: 52.0% $\rightarrow$ **55.1%** (60.1% $\rightarrow$ **61.0%**) | | *NEUROD2*: 44% $\rightarrow$ **60%** | *NEUROG2*: 44% $\rightarrow$ **58%** |
| Cortex circuit rank promotions (binary $\sigma_t(p) \rightarrow$ **scPRIME**) | *GRIN1*: #819 $\rightarrow$ **#1** | *KCNQ2*: #418 $\rightarrow$ **#2** | *NEUROD1*: #183 $\rightarrow$ **#10** | *EMX2OS*: #74 $\rightarrow$ **#8** |

**Table S5. Continuous hematopoietic differentiation trajectory conservation on human hematopoiesis (1,974 FACS-annotated cells).** Spearman correlation ($\rho$) between HSC-rooted diffusion pseudotime (DPT) and canonical developmental hierarchy depth along the erythroid (HSC $\rightarrow$ MPP $\rightarrow$ CMP $\rightarrow$ MEP), myeloid (HSC $\rightarrow$ MPP $\rightarrow$ CMP $\rightarrow$ GMP $\rightarrow$ monocyte) and lymphoid (HSC $\rightarrow$ MPP $\rightarrow$ LMPP $\rightarrow$ CLP/pDC) branches, across all single cells and across the nine stage medians, alongside 15-nearest-neighbor cross-stage developmental-tree transition fidelity. Best values in bold.

| Method | Erythroid $\rho$ | Myeloid $\rho$ | Lymphoid $\rho$ | All-cell DPT $\rho$ | Stage-median $\rho$ | Tree transition fidelity |
| --- | --- | --- | --- | --- | --- | --- |
| scPRIME | **0.626** | **0.818** | 0.794 | **0.865** | **0.953** | **0.964** |
| SnapATAC2 | 0.474 | 0.730 | **0.813** | 0.811 | **0.953** | 0.947 |
| PCA | 0.582 | 0.746 | 0.717 | 0.811 | **0.953** | 0.934 |
| ArchR | 0.398 | 0.653 | 0.672 | 0.747 | **0.953** | 0.962 |

**Table S6. Software versions and recommended workflow parameters of all competing methods.**

| Method | Version | Recommended workflow and key parameters |
| --- | --- | --- |
| PCA | scikit-learn 1.7.2 / Scanpy 1.12.1 | Library-size normalization (`target_sum=1e4`), $\log(1 + x)$ transformation and top 30 principal components (`n_comps=30`). |
| ArchR | v1.0.3 (R 4.1.2) | Official fragment pipeline: `createArrowFiles` (500 bp genome-wide `TileMatrix`) followed by `addIterativeLSI(useMatrix="TileMatrix", iterations=2, dimsToUse=1:30)`. |
| SnapATAC2 | v2.9.0 (Python) | Official fragment spectral workflow: `import_fragments`, `add_tile_matrix`, `select_features` and `spectral` Laplacian eigenmap embedding (30 dimensions). |
| scAGDE | v0.0.15 (`5da06f5`) | Official two-stage workflow: chromatin-accessibility autoencoder peak selection followed by 2-layer GCN encoder and dual Bernoulli/inner-product graph decoder (default latent dimension and learning schedule). |
| chromVAR | v1.5.0 (R / Bioconductor) | `filterPeaks`, `addGCBias`, `motifmatchr::matchMotifs` ($p = 5 \times 10^{-5}$, JASPAR2020 or human CIS-BP) and `computeDeviations` (50 GC/accessibility-matched background iterations); top 32 PCs of finite deviation $z$-scores for cell clustering and deviation $z$-scores for motif ranking/activity. |
| scBasset | v0.1 (TensorFlow 2.8.0) | Peak filtering at `min_pct_cells=0.05`, 1,344 bp peak DNA sequences, CNN architecture with bottleneck dimension 32, `batch_size=128`, `lr=0.01` and `epochs=1000`; cell embeddings via `get_cell_embedding` and TF scores via in silico dinucleotide-shuffled motif insertion (`motif_score`). |
| CellSpace | v0.0.6 (C++ / R) | Official sequence-informed joint cell and $k$-mer embedding ($k = 8$, latent dimension 30, default negative sampling and training epochs), mapping JASPAR2020/CIS-BP motifs via `add_motif_db` cosine similarity in shared space. |
| SIMBA | v1.1 (PyTorch-BigGraph) | Official peak–motif graph workflow: `filter_peaks(min_n_cells=5)`, `pca(n_components=30)`, `select_pcs_features(n_pcs=10)`, graph construction with cell–peak and peak–motif edges, `pbg_train(dimension=50, auto_wd=True)` and entity queries via `compare_entities`. |

### S3 Additional results

This section collects the cross-dataset benchmark, the contingency matrices, the ablation figure, seed stability, runtime, ENCODE ChIP-seq support, five-method hematopoietic motif bifurcation and cortical single-cell TF activity UMAPs referred to in the main text.

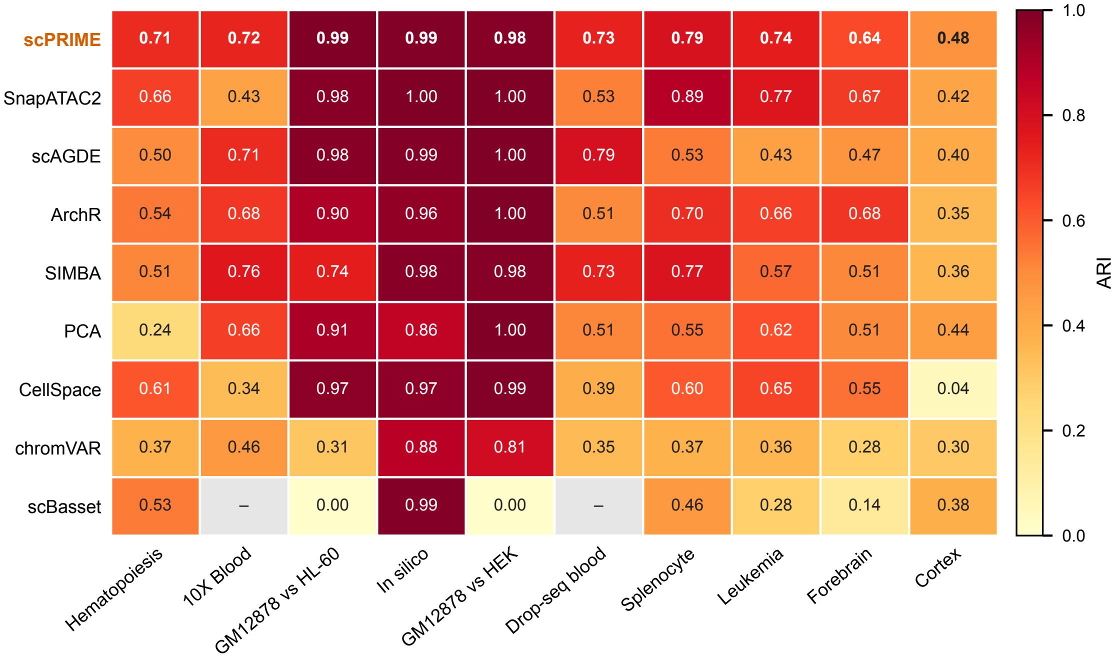



**Figure S1. Per-dataset clustering benchmark.** ARI of each method on each of the ten datasets. Dashes denote datasets for which scBasset results were not available; its means in Fig. 2a of the main text are computed over the remaining eight datasets.

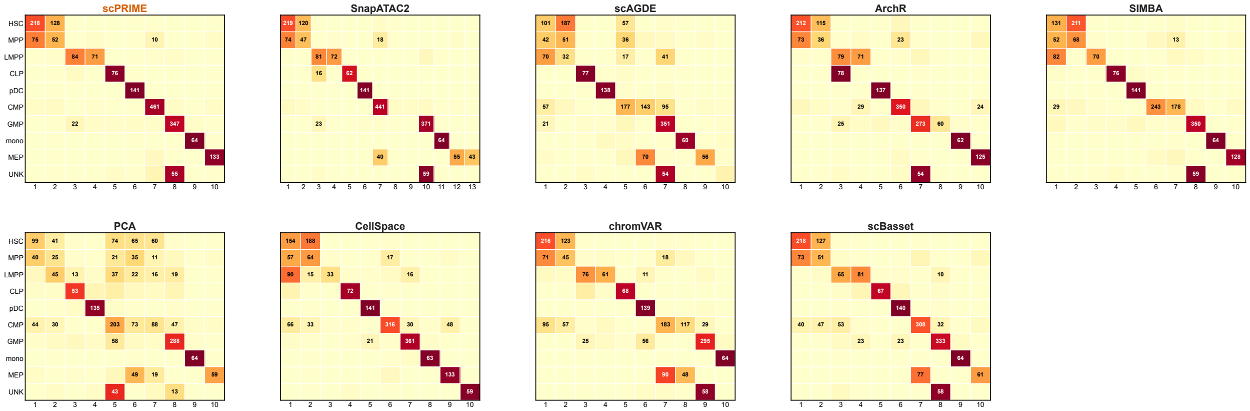



**Figure S2. Cluster–reference contingency matrices** of scPRIME and baseline embeddings for the human hematopoiesis dataset. Color intensity denotes the fraction of each reference population assigned to each cluster, and numbers denote cell counts.

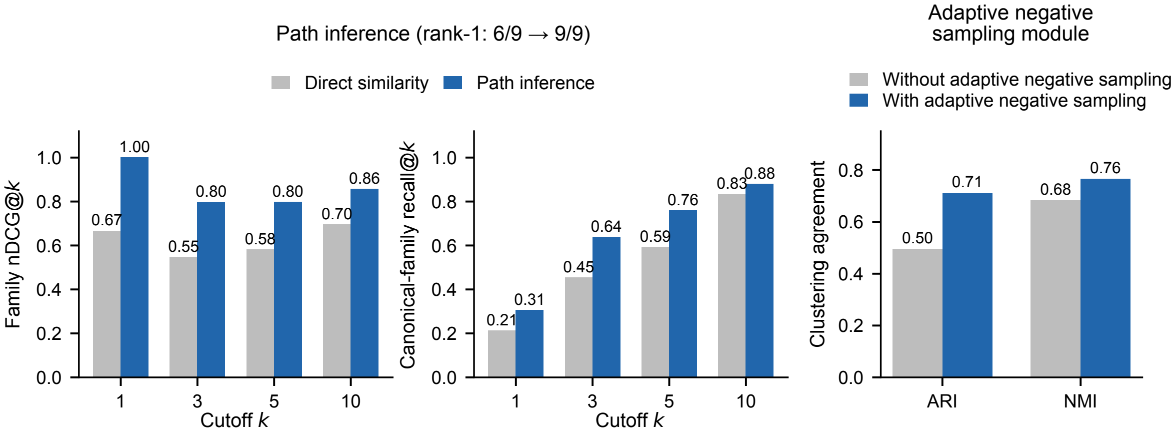


**Figure S3. Ablation study on the human hematopoiesis dataset.** Left and middle, family nDCG@$k$ and canonical-family recall@$k$ of motif-family rankings obtained by path inference (blue) and by direct cell–motif similarity on the same embedding (gray). Right, clustering agreement of cell embeddings with and without the adaptive negative sampling module, using Leiden clustering at a fixed resolution.

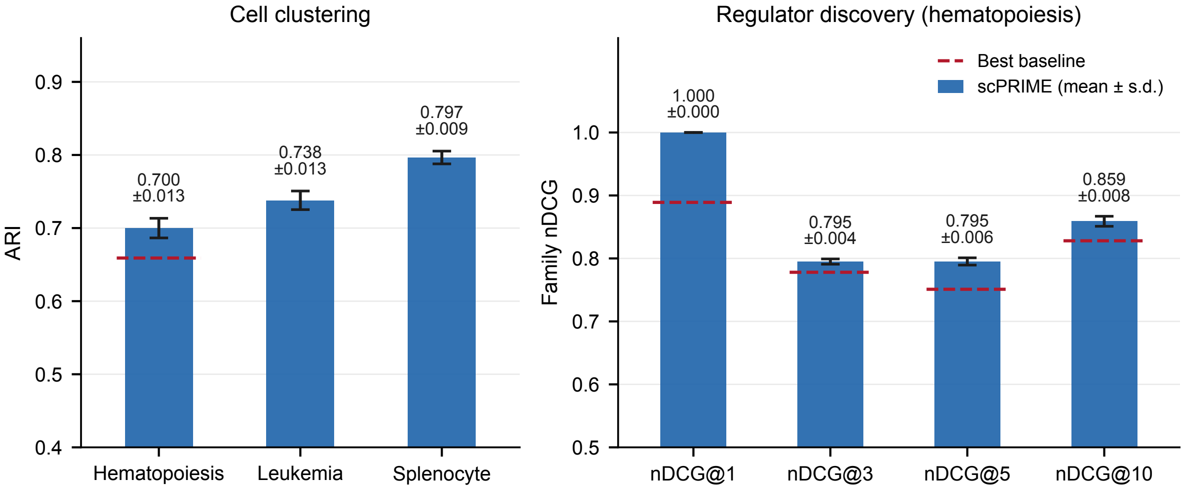


**Figure S4. Stability across random seeds.** Left, ARI of scPRIME across independent random seeds on three datasets (bars and error bars show mean ± s.d.). Right, family nDCG of motif-family rankings across five independent random seeds in human hematopoiesis (mean ± s.d.). Dashed red lines indicate the best competing baseline on human hematopoiesis (SnapATAC2 for ARI at 0.659; chromVAR or CellSpace for nDCG@$k$, with 0.889 at nDCG@1 and 0.828 at nDCG@10). Across random seeds, the standard deviation was 0.009–0.013 for ARI and 0.004–0.008 for nDCG@3–10 (with all five runs achieving nDCG@1 of 1.000 and exceeding the best baseline on nDCG@10).

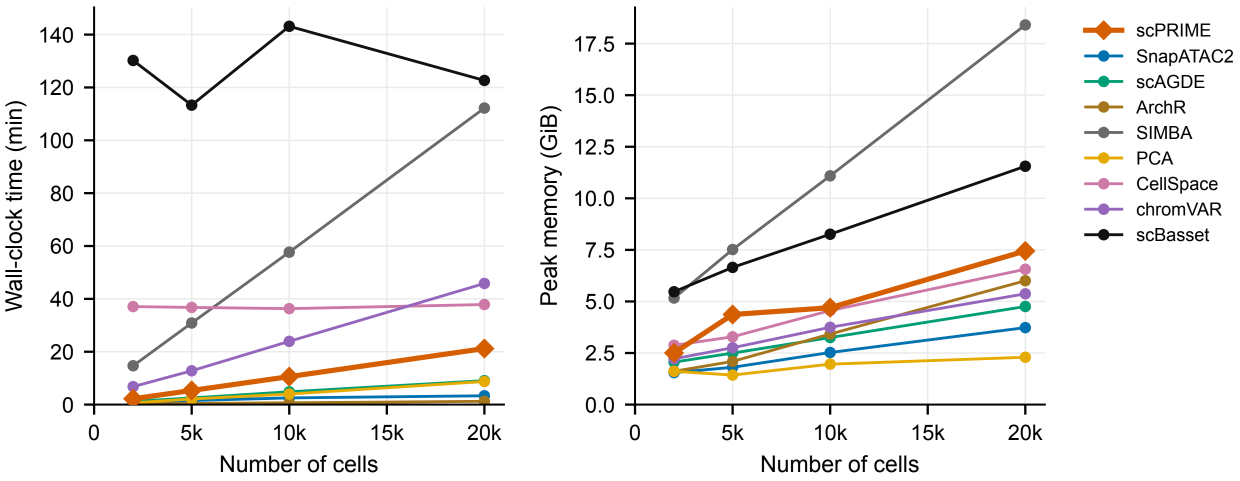


**Figure S5. Runtime and memory usage across dataset sizes.** Wall-clock time (left) and peak memory (right) of scPRIME and eight baseline methods on 2,000, 5,000, 10,000 and 20,000 cells subsampled from the Drop-seq blood dataset, with each method run in its recommended environment on the same machine. Times include preprocessing, training and export of the cell representation.

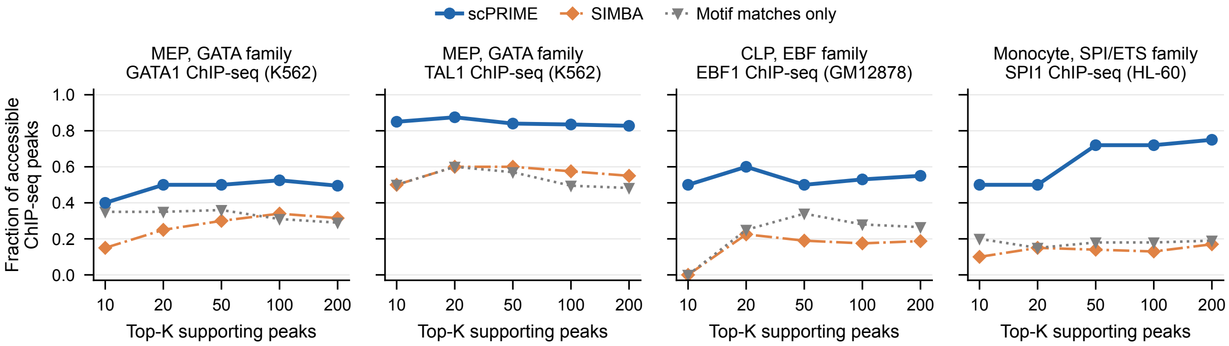


**Figure S6. ENCODE ChIP-seq support of cell-type-accessible supporting peaks.** Fraction of the top $K$ supporting peaks ($K = 10, 20, 50, 100, 200$) that are both accessible in the queried cell type ($\sigma_t(p) > 0.5$ and accessible in $\geq 5\%$ of target cells) and bound by the corresponding TF in ENCODE ChIP-seq (GATA1 and TAL1 in K562 cells for the GATA family in MEP, EBF1 in GM12878 cells for the EBF family in CLP, and SPI1 in HL-60 cells for the SPI/ETS family in monocytes), comparing scPRIME with native SIMBA and motif matches only. Ranking solely by static motif match counts or native SIMBA inner products selects regions that are closed in CLP and monocyte cells, yielding 0.0% functional overlap at top 10 in CLP and 10.0%–20.0% in monocytes, whereas scPRIME ranks first across all four benchmarks.

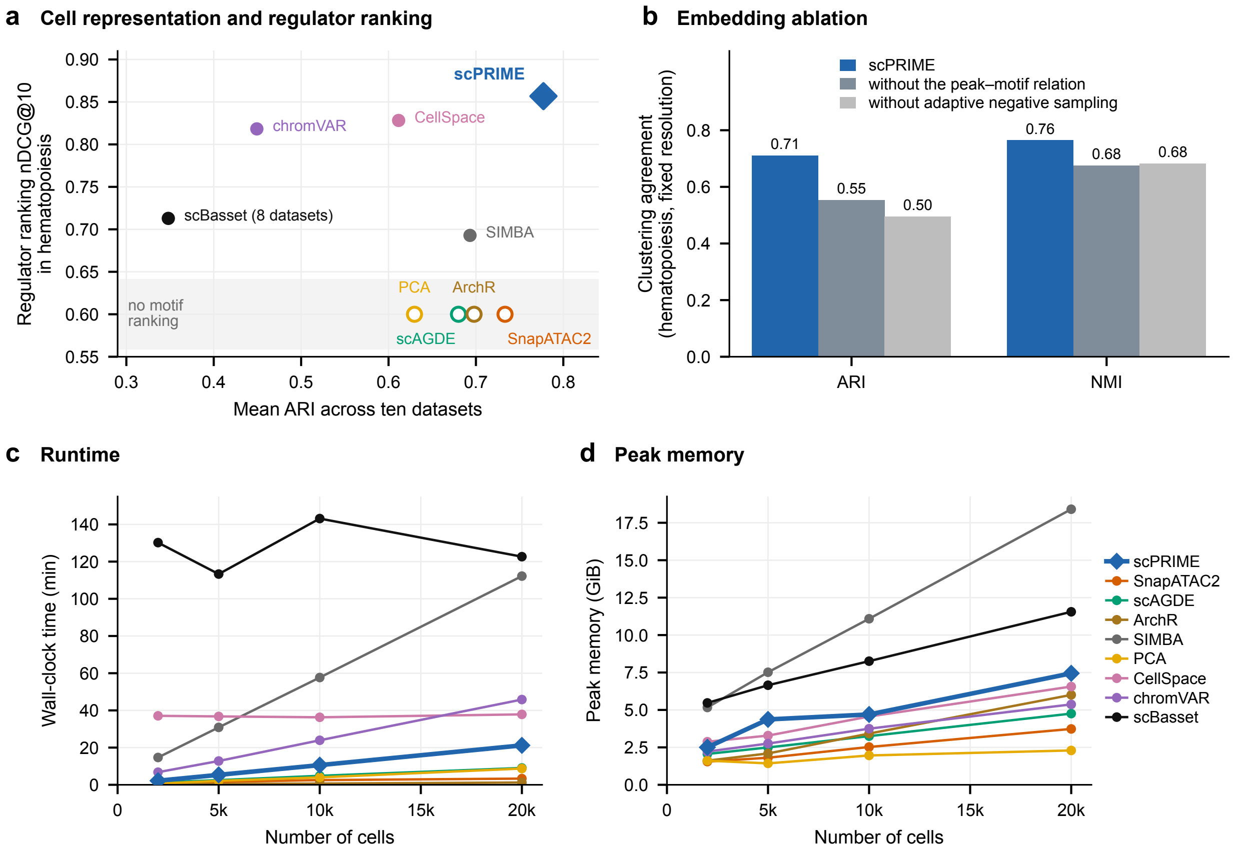


**Figure S7. Joint performance, embedding ablation, runtime and memory usage. a,** Mean ARI across the ten datasets against nDCG@10 of regulator ranking in hematopoiesis for each method; methods without a motif output are placed in the shaded band, and the ARI of scBasset is averaged over eight datasets. **b,** ARI and NMI on the hematopoiesis dataset at a fixed Leiden resolution for scPRIME and for embeddings trained without the peak–motif relation or without adaptive negative sampling. **c,d,** Wall-clock time (**c**) and peak memory (**d**) on 2,000 to 20,000 cells subsampled from the Drop-seq blood dataset, including preprocessing, training and export.

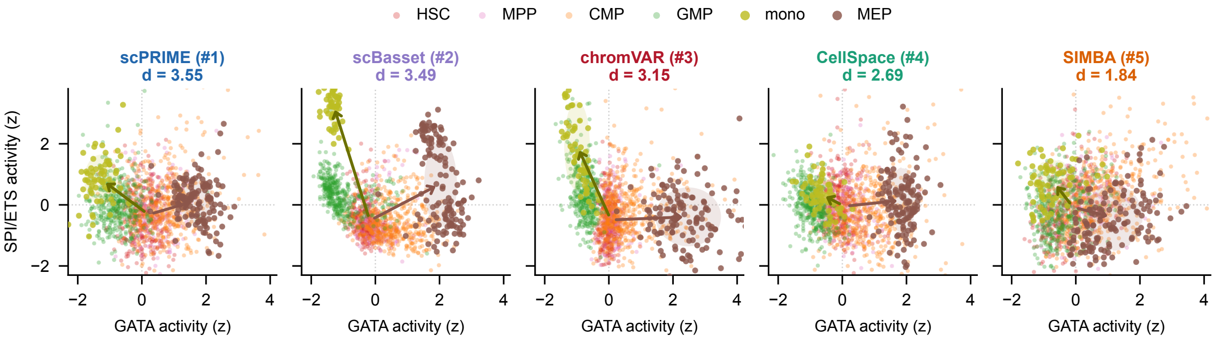


**Figure S8. Single-cell erythroid–myeloid motif bifurcation across all five methods.** Standardized GATA versus SPI/ETS motif activity across 1,595 hematopoietic progenitor and terminal cells (HSC, MPP, CMP, GMP, monocyte and MEP) for scPRIME ($d = 3.55$, ranked #1), scBasset ($d = 3.49$), chromVAR ($d = 3.15$), CellSpace ($d = 2.69$) and SIMBA ($d = 1.84$, collapsed). Arrows connect the stem progenitor centroid (HSC/MPP) to the terminal erythroid (MEP) and myeloid (monocyte) centroids; ellipses indicate 1-s.d. contours of terminal populations.

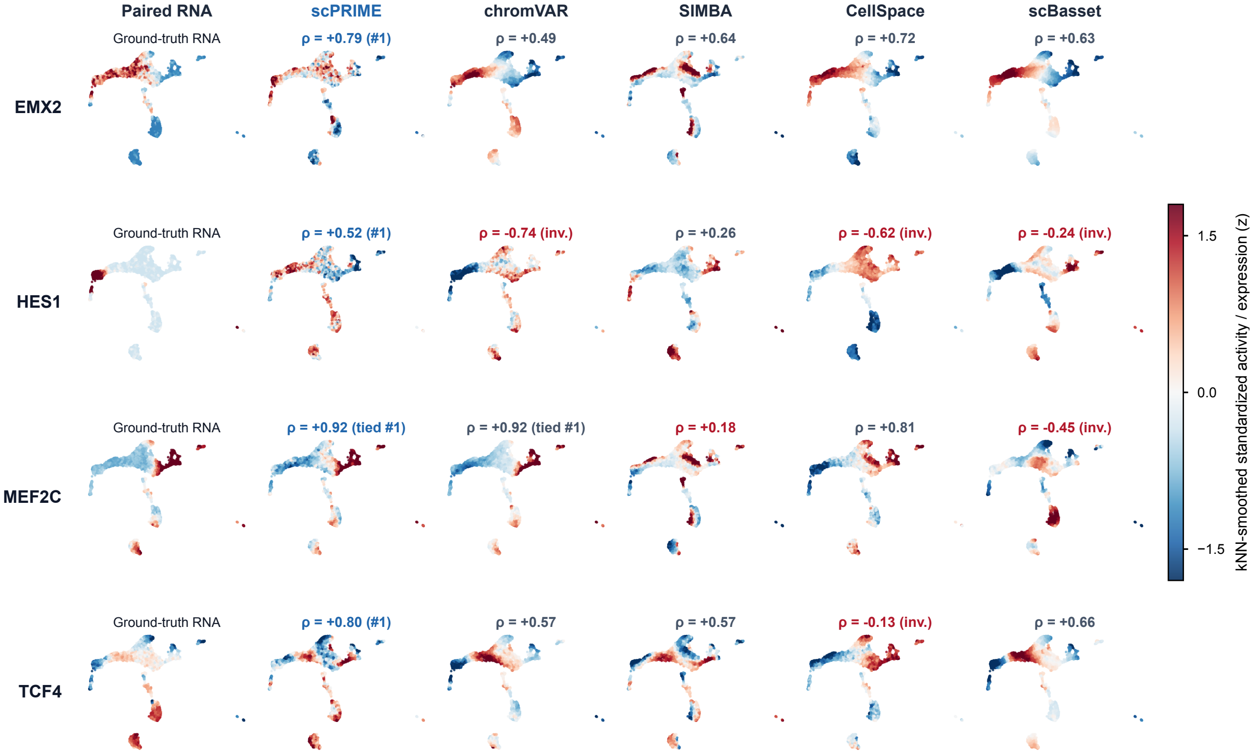



**Figure S9. Single-cell manifold patterns of neurogenic TFs across all five methods on the developing human cortex UMAP (8,519 cells).** Rows show four master cortical TFs (*EMX2*, *HES1*, *MEF2C* and *TCF4*); columns compare kNN-smoothed ground-truth paired RNA expression with inferred single-cell motif activities from scPRIME, chromVAR, SIMBA, CellSpace and scBasset under a unified RdBu_r color scale ($[-1.8, 1.8]$). Every baseline method exhibits spatial polarity inversion ($\rho < 0$, marked *inv.*) or severe signal loss on at least one master regulator (e.g., chromVAR $\rho = -0.74$ on *HES1* and $+0.49$ on *EMX2*, scBasset $\rho = -0.45$ and SIMBA $\rho = +0.18$ on *MEF2C*, and CellSpace $\rho = -0.62$ and $-0.13$ on *HES1* and *TCF4*), whereas scPRIME ranks first (or tied for first with chromVAR on *MEF2C* at $\rho = +0.92$) and preserves the true spatial expression gradient across all four TFs.

[13] Alicia Schep. motifmatchr: Fast motif matching in R. R package, Bioconductor, 2019.
